# Molecular and circuit architecture of brainstem control of bladder interoception

**DOI:** 10.64898/2026.12.03.770842

**Authors:** Lite Yang, Hugo P. Greenhill, Fang Liu, Yufen Zhang, Masahiro Kawatani, Zhaotong Lu, Joye Zheng, Ruichen Tao, Takao Okuda, Hannah Hahm, Nia Harrigan, Ayesha Ali, Monique R. Heitmeier, Vijay K. Samineni

**Affiliations:** Washington University Pain Center, Department of Anesthesiology, Washington University School of Medicine, St. Louis, MO, USA; Neuroscience Graduate Program, Division of Biology & Biomedical Sciences, Washington University School of Medicine, St. Louis, MO, USA

## Abstract

The ventromedial medulla (VMM) regulates pelvic interoception through broadly collateralized brain and spinal projections, yet how distinct neurons achieve functional specificity remains unclear. Here, we integrated single-nucleus and spatial transcriptomics, multiplexed projection tracing, and activity profiling to define the multi-modal architecture of the mouse VMM in cystitis-induced bladder pain and dysfunction. We identified 36 VMM neuronal subtypes, with ascending and descending projections occupying distinct spatial territories. Activity profiling revealed that cystitis differentially recruited molecularly distinct sacral spinal-projecting VMM populations. These findings reveal a high-resolution framework for studying brainstem control of pelvic interoception and organ function.

## Introduction

The medullary neural circuits form a principal interface between the brain and the body, continuously coordinating and rapidly adapting the nervous system to internal needs and changing behavioral demands (*1–7*). The ventromedial medulla (VMM), a cluster of raphe and reticular nuclei, is strategically positioned to orchestrate context-dependent broadcast output to the brain-spinal cord neuraxis. VMM neurons collateralize across brain and multiple spinal segments (*8–16*), suggesting an architecture capable of coordinating distributed bodily processes. Functionally, the VMM has been implicated in the bidirectional control of nociception (*17–28*), motor tone and control (*1, 2, 29–34*), and pelvic floor coordination (*2, 35–42*). However, it remains unclear how the VMM employs characteristic patterns of collateralization to engage brain and spinal targets with sufficient specificity to modulate distinct body functions, partially due to a lack of high-resolution anatomical and molecular neuronal map of the VMM (*43, 44*), hindered by the highly diverse and yet tightly packed VMM neurons.

Pelvic organ interoception and modulation provides a particularly revealing test of an organizational principle in which distinct neurotransmitter and anatomical output in the VMM carries parallel yet opposing control over unique body compartments. While bladder sensation remains persistently silent throughout the day, micturition requires coordinated regulation of sensory signals, initiation of a behavioral strategy, then bladder contraction and outlet control. These functions must be integrated during normal bladder filling and voiding yet become differentially altered in disease states such as interstitial cystitis to produce bladder hypersensitivity and overactivity. The VMM is positioned to coordinate these processes through its descending projections to lumbosacral spinal circuits (*37, 41, 45–47*), yet these projections have never been dissected into distinct molecular or anatomical channels. Pelvic organ control may reflect a general principle by which the VMM partitions its control over autonomic, sensory, and motor systems.

Here, we constructed a multi-modal single-cell atlas of the mouse VMM that links molecular identity, spatial organization, and projection targets. We combined single-nucleus RNA-seq (snRNA-seq), Xenium spatial transcriptomics, multiplexed projection tracing with Projection-TAGs across five brain and eight spinal targets (*48*), and activity-dependent transcriptional profiling in cyclophosphamide (CYP)-induced cystitis. We used this atlas to pinpoint VMM neuronal populations recruited during cystitis and tested their roles in bladder sensation and function. Together, these data show how a broadly projecting brainstem output is organized and identify candidate descending pathways involved in bladder interoception, providing a framework for understanding how the brain partitions and coordinates its regulation of internal organs.

## Results

### A framework for multi-modal profiling of the mouse VMM at single-cell resolution

To define how the VMM organizes its long-range projections across the brain-body axis, we used Projection-TAGs, a retrograde AAV-based platform that enables multiplexed projection tracing through RNA barcodes and single-cell transcriptomic profiling (*48*), to sample 13 VMM projection targets spanning ascending brain and descending spinal projections (*8, 9, 21*) (Fig. 1A, S1). For descending projections, we simultaneously labeled both spinal DH and VH targets across four spinal segments (cervical, thoracic, lumbar, and sacral), sampling VMM projections throughout the spinal cord. In a complementary cohort, we simultaneously labeled five ascending brain projection targets, including the mediodorsal nucleus (MD) and the parafascicular nucleus (PF) of the thalamus, the zona incerta (ZI), the periaqueductal gray (PAG), and Barrington’s nucleus/locus coeruleus (B/LC), together with DH targets at four spinal segments mentioned above. Glutamatergic and GABAergic VMM projections to these targets were confirmed orthogonally (Fig. S2, Movie S1,2).

**Fig. 1.**
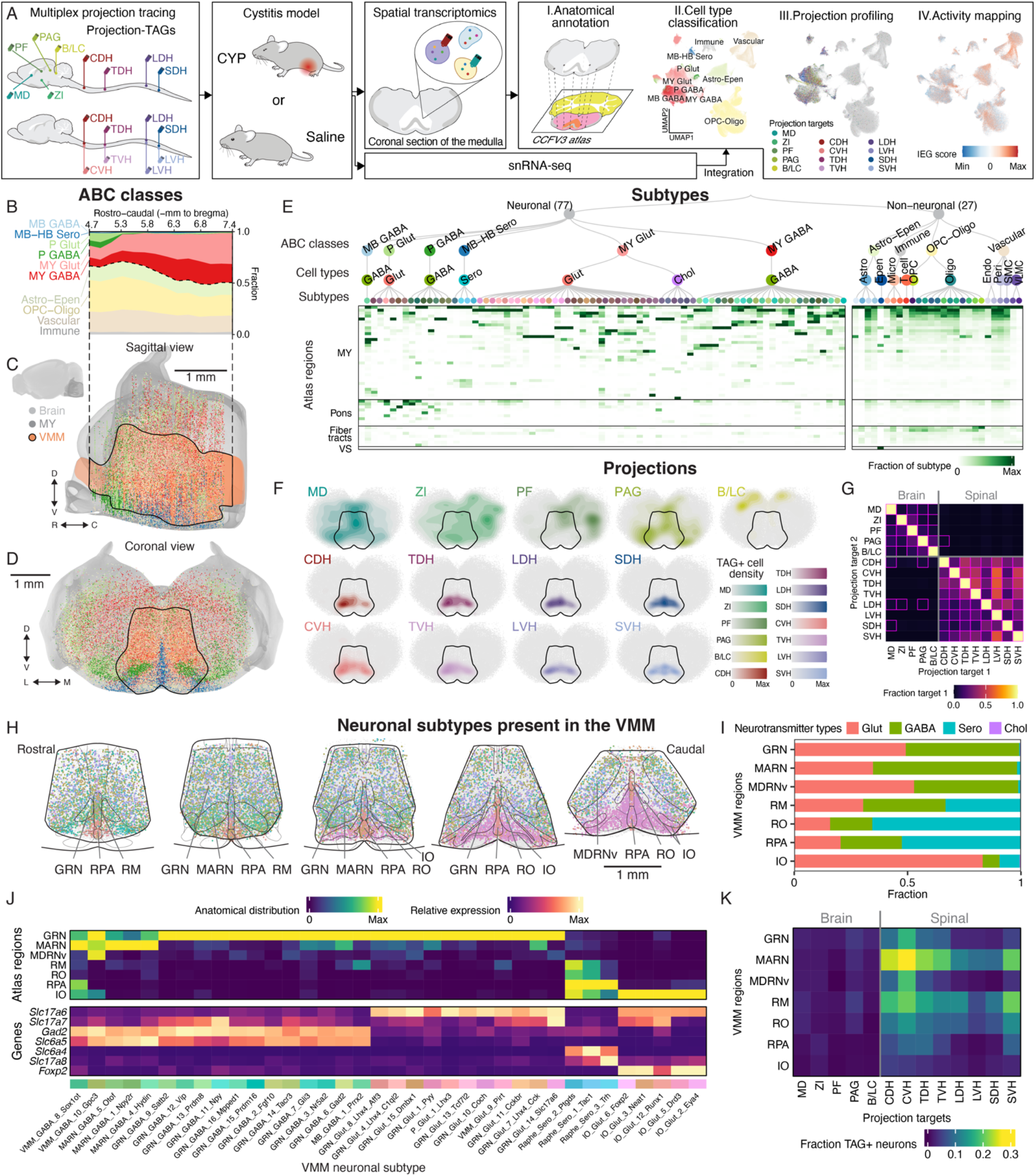
A multi-modal single-cell atlas of the mouse medulla. **(A)** Experimental design. Projection-TAGs were injected into 13 projection targets of the VMM: five ascending brain targets (MD, ZI, PF, PAG, B/LC) and the dorsal horn (DH) and ventral horn (VH) of the cervical (C), thoracic (T), lumbar (L) and sacral (S) spinal cord. The targets were multiplexed and labeled in separate cohorts. **(B)** Area plot shows the proportion of atlas cells by ABC class along the rostro-caudal axis. Tick marks on the top axis delimit the five rostro-caudal groups used for grouped coronal views throughout (4.7–5.3], (5.3–5.8], (5.8–6.3], (6.3–6.8], and (6.8–7.4], −mm to bregma. **(C, D)** Pseudo three-dimensional atlas of Xenium cells registered to the medulla in CCF space, colored by ABC class (colors as in 1B) and shown within the CCF meshes of the brain (light gray), MY (dark gray) and VMM (orange and black outline). 1C, sagittal view of all Xenium sections overlaid; 1D, coronal view of all Xenium sections overlaid. D, dorsal; V, ventral; R, rostral; C, caudal; L, lateral; M, medial. Scale bars, 1 mm. **(E)** Hierarchical tree of the 77 neuronal and 27 non-neuronal clusters, with a heatmap of the fraction of cells assigned to each atlas region for each subtype. Neuronal cell types were assigned based on their neurotransmitter types. See Fig. S6B for the labeled heatmap of neuronal subtypes. **(F)** Density of TAG+ neurons for each of the 13 projection targets in a coronal view of all Xenium sections overlaid; gray, all cells; black outline, VMM. **(G)** Pairwise collateral matrix across the 13 targets. Heatmap colored by fraction of target-1 TAG+ neurons co-expressing target-2 TAG. Collateral, measured as the overlap of TAGs, was tested with hypergeometric tests with Bonferroni correction. Overlaps with adjusted p < 0.05 that include more than 2% of target-1 TAG+ neurons were highlighted on the heatmap. See Table S5. **(H)** VMM neuronal subtypes in coronal views of the VMM, generated by grouping and overlaying Xenium sections into five rostro-caudal groups (see 1B for grouping). Cells are colored by subtype (colors as in 1J); gray, other cells; VMM regions (GRN, MARN, MDRNv, RM, RO, RPA, IO) outlined. Scale bar, 1 mm. **(I)** Fraction of VMM neurons of each neurotransmitter type (Glut, glutamatergic; GABA, GABAergic; Sero, serotonergic; Chol, cholinergic) in each VMM region. **(J)** The 36 VMM neuronal subtypes, ordered by hierarchical clustering on region enrichment and marker gene expression. Left, fraction of each subtype’s cells per VMM region; right, expression of marker genes. **(K)** Projection strength of neurons in each VMM region for each of the 13 targets.

We next constructed a spatially resolved atlas of the medulla by profiling 78 thin coronal medulla sections from eight mice that received Projection-TAGs using Xenium in situ spatial transcriptomics with a 347-gene panel (Fig. S3, S4A, B Table S1,2, Methods). Using morphology staining, we performed cell segmentation and generated a pseudo three-dimensional atlas by registering each Xenium section to the Allen Common Coordinate Framework (CCF) (*49*), assigning each cell an atlas region and a three-dimensional coordinate in the CCF space (Fig. 1C, D, S3A-H, Methods). The atlas covers most of the rostro-caudal extent of the medulla, including the VMM, and sparsely samples adjacent pons, fiber tract, and ventricle regions (Fig. S3I-J, Table S3). The transcriptional gradient agrees with the atlas registration and is consistent across experimental animals (Fig. S4C-F).

To assay the whole transcriptome of VMM cell types, we prepared 18 snRNA-seq libraries from micro-dissected VMM samples (Fig. S4G, H, Table S1). Integrating Xenium cells and snRNA-seq nuclei (referred as cells hereafter) produced highly concordant transcriptional profiles between platforms (Pearson’s *r* = 0.77 ± 0.04 per transcriptional class, Fig. S4I, J). After quality control, the integrated atlas included 937,307 high-quality cells, including 345,518 neuronal and 591,789 non-neuronal cells (Methods). Transcriptional clustering identified 77 neuronal and 27 non-neuronal clusters. We employed a three-tiered annotation framework that assigned each cluster with an Allen Brain Cell (ABC) class, a cell type, and a subtype (Fig. 1B, E, S5-7, Table S4, Methods).

To incorporate projection profiling, we next assigned projection targets to individual cells based on the Projection-TAGs they express (Methods). Projection-TAGs have been shown to label projection neurons in snRNA-seq data with high specificity and efficiency (*48*). We further showed here that Projection-TAGs faithfully label projections neurons in the Xenium data, as the true-positive rate is 28.5 times higher compared to the false-positive rate (Fig. S4K), and across projection targets, Projection-TAGs label neurons 10.7 times more frequently than non-neuronal cells (Fig. S4L). We subsequently estimated the projection strength of each neuronal subtype for each projection as the fraction of TAG+ cells significantly higher than baselines (Fig. S6C, Table S5, Methods). Co-labeling of distinct Projection-TAGs within individual cells further allowed us to assess whether a given subtype sends axonal collaterals to multiple brain and spinal targets (Table S5).

Together, we established an integrated atlas that simultaneously describes the molecular identity, anatomical organization, and projection architecture of diverse medulla cell types. This framework provides a single-cell, multi-modal map of how molecularly defined medullary populations are distributed and how their projections are organized across the brain–body axis.

### Medullary cell types and projections are molecularly and spatially organized

Medullary neurons were classified into four cell types based on neurotransmitter types: 49.9% glutamatergic, 41.5% GABAergic, 5.4% cholinergic, which co-express *Slc17a6*, and 3.2% serotonergic neurons. These neuronal populations exhibited distinct spatial distributions, with glutamatergic neurons broadly forming across medullary regions and GABAergic neurons showing more spatially restricted and regionally variable enrichment, cholinergic neurons formed a smaller population concentrated in anatomically defined motor nuclei, and serotonergic neurons were concentrated in the raphe nuclei (Fig. S8A,C). While most neurons were transcriptionally characterized as medulla neuronal classes, about 14% of neurons registered to the rostral medulla (bregma −4.7 to −5.3 mm) were transcriptionally similar to midbrain or pons neuronal classes, suggesting a transcriptional transition at the medulla–pons boundary (Fig. 1B,C). Neurons showed distinct anatomical organization across medullary nuclei, whereas non-neuronal cells were more spatially dispersed (Fig. S8B,D). Regions with related physiological functions also had more similar neuronal subtype compositions than functionally dissimilar regions (Fig. S8C-E), indicating a coordinated molecular and anatomical organization that may support the diverse functions of the medulla.

We next asked whether this organization extends to medullary projections. Descending spinal-projecting neurons formed tightly restricted midline and paramedian bands in the VMM, whereas ascending brain-projecting neurons were distributed more broadly (Fig. 1F, Fig. S9A,B). These ascending and descending projections were also largely segregated at the single-cell level: only 2.1% of TAG+ neurons were co-labeled by both brain and spinal TAGs, an overlap not exceeding chance (Fig. S9C). Consistently, of the 73 projection target combinations that occurred more often than by chance (Fig. S9D), only 5 combinations spanned both brain and spinal targets and accounted for 0.2% of TAG+ neurons. However, collateralizations were significant within each pathway, with 34.1% of spinal-projecting neurons labeled for multiple spinal TAGs and 14.2% of brain-projecting neurons labeled for multiple brain TAGs (Fig. 1G). On the molecular level, 44 neuronal subtypes exhibited significant Projection-TAG expression, and 35 sent both ascending and descending projections (Fig. S6C). Within the ascending pathway, a subset of subtypes was strongly biased toward a single brain target (fraction at least four-fold higher than that to the next-highest brain target). MY_Chol_2, MARN_GABA_1 and GRN_GABA_7 were preferentially directed to the PAG (4–4.5-fold), whereas MY_Glut_16 was preferentially directed to the B/LC (16.5-fold) (Fig. S6C). Within subtypes, brain- and spinal-projecting neurons often occupied different anatomical positions, with spinal-projecting neurons generally located more medial, ventral, and caudal than brain-projecting neurons within the medulla (Fig. S9E). Overall, ascending and descending projections arise largely from shared transcriptional subtypes but from distinct and spatially offset neuronal populations.

### Transcriptionally diverse neuronal subtypes present in the VMM

The VMM is a heterogeneous anatomical domain that integrates sensory, autonomic, and motor signals with extensively collateralized axons distributing signals across multiple brain regions and spinal segments. However, how its molecularly defined neuronal populations are organized across constituent nuclei and projection targets remains incompletely understood. Anatomically, we defined the VMM as the continuous space comprising the following CCF regions (Fig. 1H, S3K, Methods): the gigantocellular reticular nucleus (GRN), magnocellular reticular nucleus (MARN), and ventral medullary reticular nucleus (MDRNv) of the medial reticular formation, the raphe magnus (RM), raphe obscurus (RO), and raphe pallidus (RPA) of the caudal raphe, and the adjacent inferior olive (IO).

Consistent with previous reports (*21, 23–25, 50–54*), glutamatergic and GABAergic neurons were intermingled in the VMM, whereas serotonergic neurons specifically resided in the raphe nuclei and cholinergic neurons were nearly absent (0.7%, Fig. 1I). As the major descending output center of the medulla, almost all VMM regions projected strongly to spinal targets with relatively weaker projections to brain targets (Fig. 1K). The IO was a notable exception with 0.8% and 4.6% of IO neurons expressing brain- and spinal-targeting Projection-TAGs, respectively, consistent with the predominant projection of olivary neurons to the cerebellum (*55*). Brain- and spinal-projecting neurons also exhibited differential distributions along the rostro-caudal axis, with brain-projecting neurons enriched rostrally and spinal-projecting neurons enriched caudally (Fig. S10D).

We identified 36 neuronal and 23 non-neuronal subtypes present in the VMM (Fig. S5A,B, S7A,D, Methods). We further annotated each VMM neuronal subtype based on their VMM region enrichment and distinct marker gene profiles (Fig. 1J, S10A-C, Table S6). We identified 24 reticular subtypes, including 10 glutamatergic subtypes expressing *Slc17a6* (VGLUT2) and 14 GABAergic subtypes co-expressing *Gad2* and the glycinergic marker *Slc6a5* (GlyT2). We also identified three raphe subtypes co-expressing the serotonergic markers *Slc6a4* (SERT) and *Slc17a8* (VGLUT3), and five IO glutamatergic subtypes uniformly co-expressing *Slc17a6* and *Foxp2*, the canonical olivary signature (*43, 56*). *Slc17a7* (VGLUT1) was more sparsely expressed in the VMM compared to *Slc17a6*, as expected for hindbrain neurons. We also identified four broad VMM neuronal subtypes (Fig. S10E, Methods). Among them, VMM_Glut_9_Pirt was localized along the rostral midline. It expressed marker genes associated with somatosensory and mechano-transductive signaling, such as *Piezo2* and *Pirt* (Fig. S10F). Non-overlapping populations within VMM_Glut_9 send ascending and descending projections (Fig. S10E).

### Molecular identities of the gigantocellular and magnocellular neurons in the VMM reticular nuclei

The VMM reticular nuclei, including GRN, MARN and MDRNv, contained 24 neuronal subtypes, some enriched uniquely in a single VMM region and others more uniformly distributed (Fig. S10A). Descending projections were much stronger than ascending projections, with 16 neuronal subtypes significantly projecting to spinal targets (Fig. 2A). Among the spinal-projecting subtypes, all subtypes were labeled more strongly by cervical and thoracic Projection-TAGs than lumbar and sacral ones, and all, except MARN_GABA_1, were labeled more strongly by ventral horn Projection-TAGs than dorsal horn ones (Fig. 2B). The relative bias toward the ventral horn is consistent with the established roles of medullary reticulospinal neurons in motor control (*3, 4, 6, 30–32, 38, 57*).

**Fig. 2.**
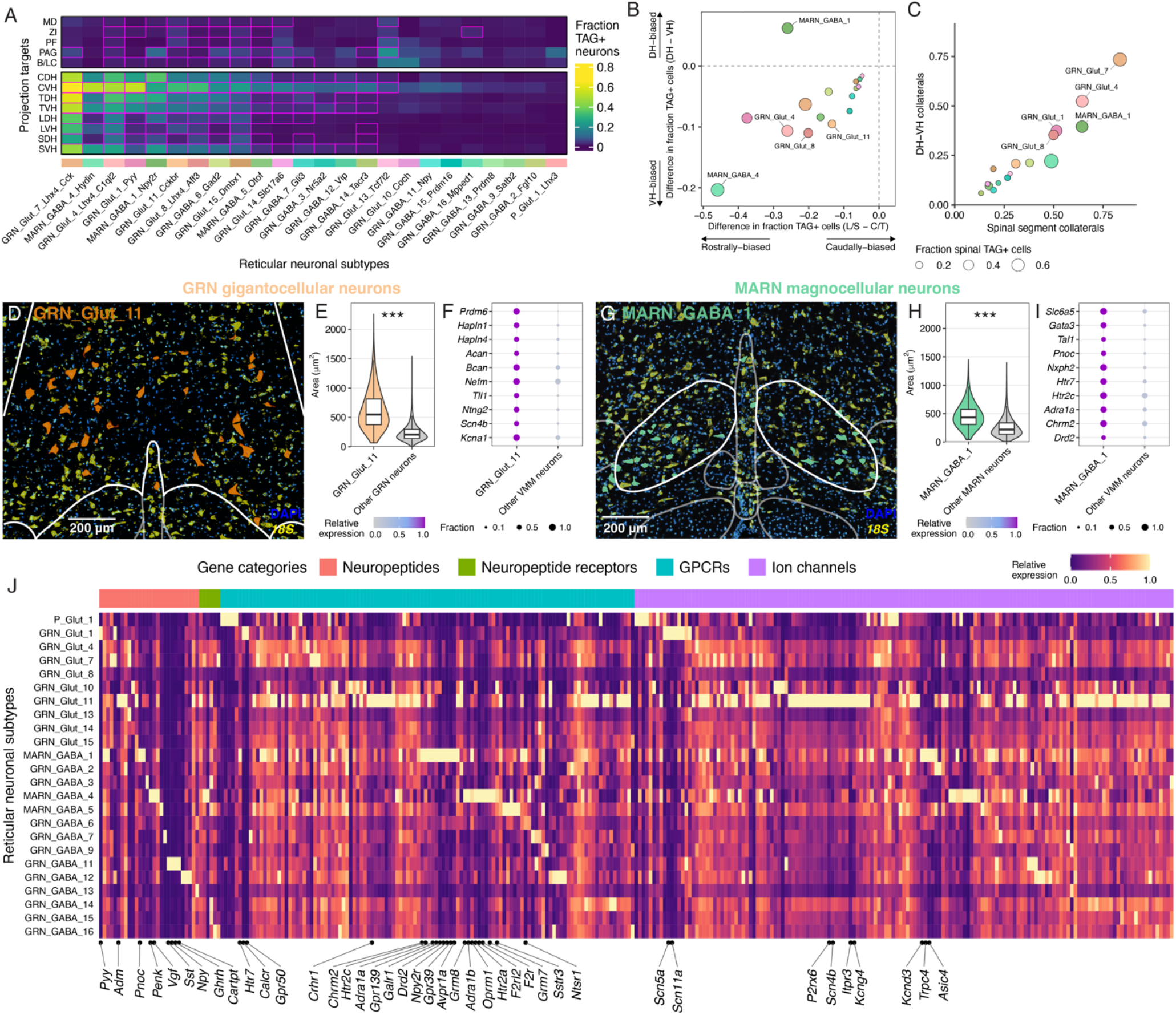
Reticular neuronal subtypes. **(A)** Projection strength of each reticular (GRN, MARN, MDRNv) neuronal subtype to the 13 targets. Heatmap colored by fraction of TAG+ neurons, calculated using cells registered to the VMM regions, and groups significantly above the baselines were highlighted; significance was tested with one-sided paired t-tests against non-specific TAG detection and TAG detection in non-neuronal cells, and BH-adjusted across targets (Methods). See Table S5. **(B)** Spinal target bias of each reticular subtype that projects to the spinal cord. The x-axis shows the bias between lumbosacral (L/S) and cervicothoracic (C/T) segments, and the y-axis shows the bias between DH and VH. **(C)** Spinal collateralization of each subtype: fraction of spinal-projecting neurons co-expressing Projection-TAGs injected into more than one spinal segment on the x-axis, and fraction of spinal-projecting neurons co-expressing Projection-TAGs injected into both DH and VH of the same spinal segment(s) on the y-axis. **(D)** A representative Xenium section with segmented GRN_Glut_11 cells overlaid in orange; white lines, GRN boundary, gray lines, other VMM region boundaries. Scale bar, 200 µm. **(E)** Cell area of GRN_Glut_11 neurons in the GRN compared with other GRN neurons. ***p < 0.001, Table S9). **(F)** Dot plot of GRN_Glut_11 selected marker genes across reticular subtypes based on snRNA-seq data. Dot size, fraction of cells with >0 count; color, scaled mean expression. **(G)** A representative Xenium section with segmented MARN_GABA_1 cells overlaid in green; white lines, MARN boundary; gray lines, other VMM region boundaries. Scale bar, 200 µm. **(H)** Cell area of MARN_GABA_1 neurons in the MARN compared with other MARN neurons. ***p < 0.001 (Table S9). **(I)** Dot plot of MARN_GABA_1 selected marker genes based on snRNA-seq data. **(J)** Heatmap of neuropeptide, neuropeptide-receptor, G protein-coupled receptor (GPCR) and ion-channel gene expression across reticular subtypes based on snRNA-seq data. See Table S7. Panels B–J use short subtype names; see Table S4 for full names.

**Fig. 3.**
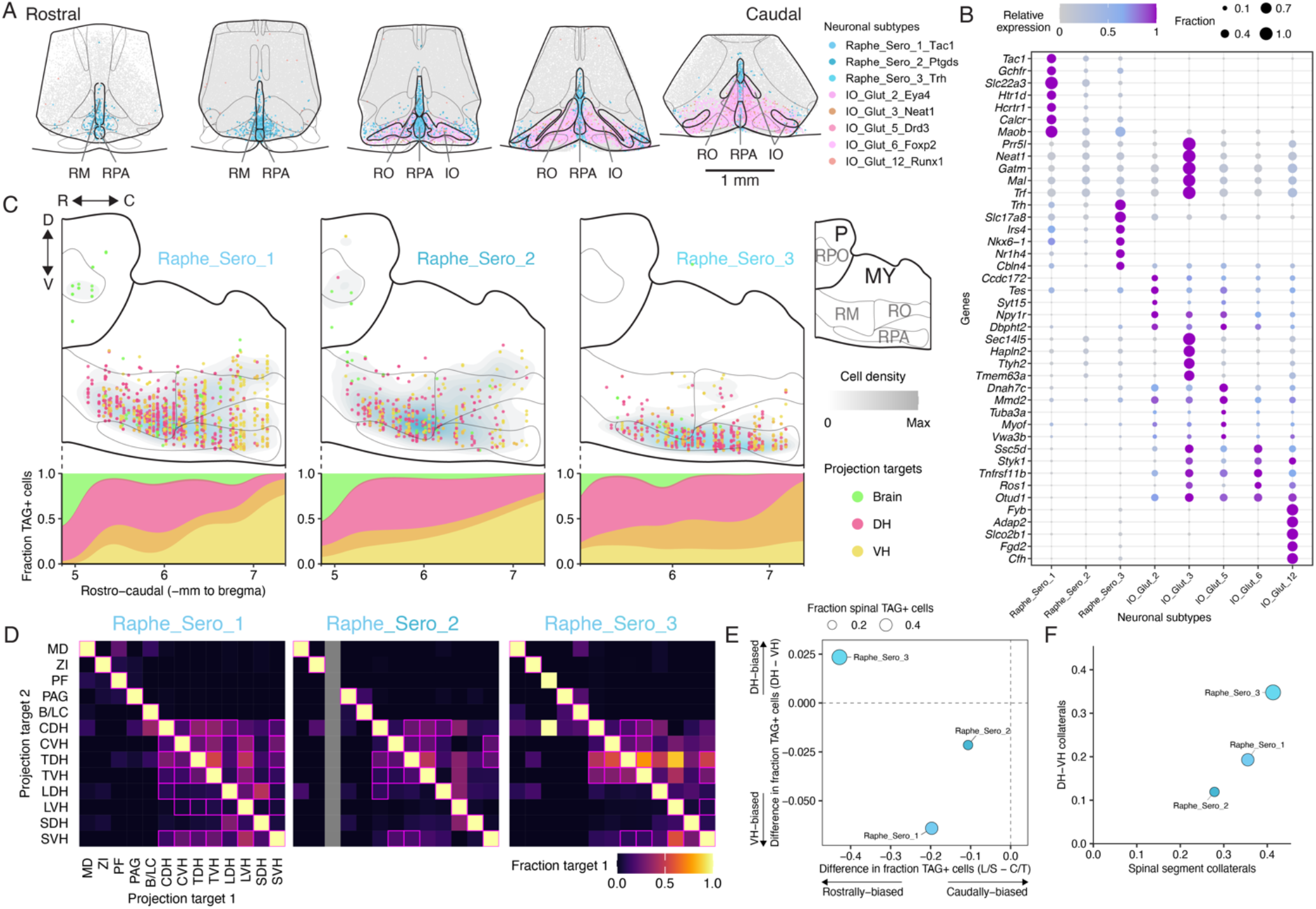
Raphe and IO neuronal subtypes. **(A)** Raphe and IO neuronal subtypes in coronal views of the VMM, generated by grouping and overlaying Xenium sections into five rostro-caudal groups (see Fig. 1B for the coordinates of each group). Cells are colored by subtypes; gray, other cells; RM, RO, RPA and IO outlined. Scale bar, 1 mm. **(B)** Dot plot of selected marker genes across the eight subtypes based on snRNA-seq data. Dot size, fraction of cells with >0 count; color, scaled mean expression. **(C)** For each serotonergic subtype: top, sagittal view of all Xenium sections overlaid, showing the cell density of the subtype in the background (gray shading) and TAG+ neurons colored by projection target group (brain, DH, VH). Lines mark the atlas region boundaries with region names displayed on the inset; bottom, smoothed fraction of TAG+ neurons projecting to brain, DH or VH along the rostro-caudal axis (−mm to bregma). Cells co-expressing Projection-TAGs from multiple groups are shown as overlaid colors. **(D)** Pairwise collateral matrix across the 13 targets for each serotonergic subtype. Heatmap colored by fraction of target-1 TAG+ neurons co-expressing target-2 TAG. Collateral, measured as the overlap of TAGs, was tested with hypergeometric tests with Bonferroni correction. Overlaps with adjusted p < 0.05 that include more than 2% of target-1 TAG+ neurons were highlighted on the heatmap. No PF-projecting neurons were identified in Raphe_Sero_2, and hence the PF column on its matrix is shown in gray. See Table S5. **(E)** Spinal target bias of each serotonergic subtype. The x-axis shows the bias between lumbosacral (L/S) and cervicothoracic (C/T) segments, and the y-axis shows the bias between DH and VH. Point size, fraction of spinal TAG+ neurons. **(F)** Spinal collateralization of each serotonergic subtype: fraction of spinal-projecting neurons co-expressing Projection-TAGs injected into more than one spinal segment on the x-axis, and fraction of spinal-projecting neurons co-expressing Projection-TAGs injected into both DH and VH of the same spinal segment(s) on the y-axis. Panels B–F use short subtype names; see Table S4 for full names.

The names GRN and MARN arose from classical Nissl-staining studies that distinguished these reticular nuclei by the characteristic morphology and size of their constituent neurons, and both regions have been known to send descending projections to the spinal cord (*12, 58–60*). Despite the advances in modern molecular techniques, the transcriptional identities corresponding to these historically defined gigantocellular and magnocellular neurons remain poorly understood. To bridge morphological and molecular classifications of the gigantocellular and magnocellular neurons, we performed unsupervised morphology clustering of VMM neurons profiled in the Xenium data (Methods). We identified a cluster of neurons with enlarged somata and thick proximal axonal and/or dendritic processes, consistent with the classical morphological signatures of gigantocellular and magnocellular neurons (Fig. S11A, B). These large neurons were found mainly in the GRN and MARN (Fig. S11B). GRN_Glut_11 was the predominant population among large neurons in the GRN, whereas MARN_GABA_1 was the largest population among those in the MARN (Fig. S11B). Most GRN_Glut_11 and MARN_GABA_1 neurons fell within this morphology cluster (Fig. S11C).

GRN_Glut_11 neurons and MARN_GABA_1 neurons had average cell areas of 626.8 and 461 µm^2^, respectively, both significantly larger than other neurons in the corresponding regions (Fig. 2D,E,G,H). GRN_Glut_11 was distinguished by a coherent transcriptional program associated with large, fast-conducting neurons and perineuronal-net organization. This signature included the transcription factor *Prdm6*, the extracellular matrix and proteoglycan genes *Hapln1*, *Hapln4*, *Acan*, and *Bcan*, the neurofilament *Nefm*, and the voltage-gated sodium- and potassium-channel subunits *Scn4b* and *Kcna1* (Fig. 2F). GRN_Glut_11 neurons projected to the spinal cord with a relative bias toward the VH, and showed collateralization across spinal targets (Fig. 2A,C). This pattern is consistent with classical descriptions of gigantocellular reticulospinal neurons, which project to the ventral and intermediate spinal gray matter and can branch across spinal levels (*61, 62*). MARN_GABA_1 co-expressed *Gad2* and *Slc6a5,* and additionally expressed transcription factors *Gata3* and *Tal1* with the neuropeptide *Pnoc* and a broad complement of monoamine and neuromodulator receptors, including *Htr7*, *Htr2c*, *Adra1a*, *Chrm2*, and *Drd2* (Fig. 2I). MARN_GABA_1 was among the subtypes with the strongest collateralization across DH and VH and across spinal segments (Fig. 2C), and it was the only subtype with greater DH than VH labeling (Fig. 2B). Therefore, GRN_Glut_11 and MARN_GABA_1 represent transcriptionally distinct populations enriched for gigantocellular neurons of the GRN and magnocellular neurons of the MARN, although large neurons in both regions remain molecularly heterogeneous.

### Expression of neuromodulatory and pain-associated genes in the VMM

Given the central role of the VMM in descending modulation of spinal transmission (*2, 17*), we next examined the expression of neuropeptides, neuropeptide-receptors, GPCRs, and ion channels across reticular subtypes, which revealed subtype-specific neuromodulatory profiles (Fig. 2J, Table S7). These genes include canonical mediators of somatosensation and pain, such as voltage-gated sodium channels *Scn11a* (NaV1.9) and *Scn5a* (NaV1.5), the acid-sensing channel *Asic4*, the purinergic receptor *P2rx6*, and the transient-receptor-potential channel *Trpc4*, etc. In addition, examining the spatial organization of neuromodulatory genes showed that opioid-system transcripts are broadly expressed across the VMM, whereas other genes, such as *Drd3*, *Th*, *Calcr*, etc. occupy discrete anatomical territories (Fig. S12). Together, these molecular patterns identify candidate reticular subtypes through which nociceptive, interoceptive, and neuromodulatory signals may shape distinct descending projections.

### Distinct neuronal subtypes in the raphe and IO of the VMM

The raphe and the IO each consisted of region-specific neuronal subtypes. Three serotonergic subtypes populated the raphe columns, whereas the IO was composed of a distinct group of glutamatergic subtypes (Fig. 3A). These region-specific neuronal subtypes accounted for most neurons in each region (Fig. S13A). We also found a rostro-caudal gradient of neurotransmitter identity within each region, with the glutamatergic fraction increasing caudally in RM, RPA and IO (Fig. S13B).

The three raphe serotonergic subtypes differed in their transcriptional profiles, anatomical distributions, and projection patterns. Raphe_Sero_1 was transcriptionally defined by *Tac1* and *Htr1d* together with *Maob*, *Calcr*, and *Hcrtr1*, and Raphe_Sero_3 by *Trh*, *Slc17a8* (VGLUT3), and *Nkx6-1* (Fig. 3B). By contrast, Raphe_Sero_2 carried comparatively few discrete markers. Within the VMM, Raphe_Sero_1 and 2 were present across all three raphe nuclei, whereas Raphe_Sero_3 was largely restricted to the RPA (Fig. 3C). All three serotonergic subtypes gave rise to both ascending and descending projections derived from non-overlapping populations (Fig. 3D). The brain-projecting neurons were highly enriched in the pontine raphe nucleus (RPO), which we sparsely sampled outside of the medulla, and the rostral RM, whereas the spinal-projecting neurons were highly enriched in the caudal raphe (Fig. 3C). Along the rostro-caudal axis, DH-projecting neurons were located more rostrally, whereas the VH-projecting neurons increased caudally (Fig. 3C). Descending serotonergic neurons exhibited significant collateralization throughout the spinal cord, with 28–43% per subtype projecting to multiple spinal segments, and 12–35% projected to both DH and VH (Fig. 3F). Across subtypes, Raphe_Sero_1 projections were slightly biased towards VH and Raphe_Sero_3 toward DH (Fig. 3E), a trend consistent with the recent report (*63*). Together, these data indicate that ascending and descending serotonergic projections arise from spatially distinct neurons, whereas individual descending neurons broadly collateralize across spinal levels and laminae.

### Cystitis-responsive VMM descending populations implicated in pain and micturition

The VMM occupies a strategic position within circuits governing micturition, visceral sensation, and nociceptive processing (*35, 46, 64–68*), but the identity of the specific VMM neuronal and projection subtypes that mediate these functions is not yet elucidated. We therefore asked how the VMM responds to the pathological visceral state during CYP-induced cystitis, which produces bladder inflammation, pain, and voiding dysfunction. To identify the VMM cellular populations acutely engaged by cystitis, we transcriptionally assayed the VMM from mice treated with CYP or saline 30 minutes after the stimulus (Fig. 1A), at which time we observed significant spontaneous behaviors defined by hunched posture and a stark reduction in normal locomotor and exploratory behaviors (Fig. 4A, S14, Methods). CYP induced modest transcriptional changes in a subset of VMM neuronal and non-neuronal subtypes (Fig. S15A,B, Table S8), suggesting cystitis did not acutely alter the VMM transcriptome significantly. To pinpoint the cell populations acutely recruited by cystitis, we performed Act-seq, which estimates cellular activity based on the expression of immediate early genes (IEGs) in individual cells (Methods). Using eight IEGs included in the Xenium panel, Act-seq identified seven VMM neuronal subtypes with increased activity and 16 with decreased activity in CYP-treated mice relative to controls (Fig. 4B, S15C,E). These activity changes were reproducible across Xenium data and showed similar trends in the snRNA-seq data, where a broad IEG panel was assayed (Fig. S15D,F). We also found seven VMM non-neuronal subtypes that were modulated by CYP (Fig. S15G). Notably, 18 of the cystitis-modulated VMM neuronal subtypes significantly projected to the sacral spinal cord (Fig. 4C), which may be involved in the modulation of bladder sensation and function (*35, 46, 64–66, 69–71*). Combining activity and projection mapping revealed a consistent trend: CYP differentially modulated the activity of sacral spinal-projecting VMM neuronal populations, activating serotonergic and GABAergic subtypes while inhibiting glutamatergic subtypes.

**Fig. 4.**
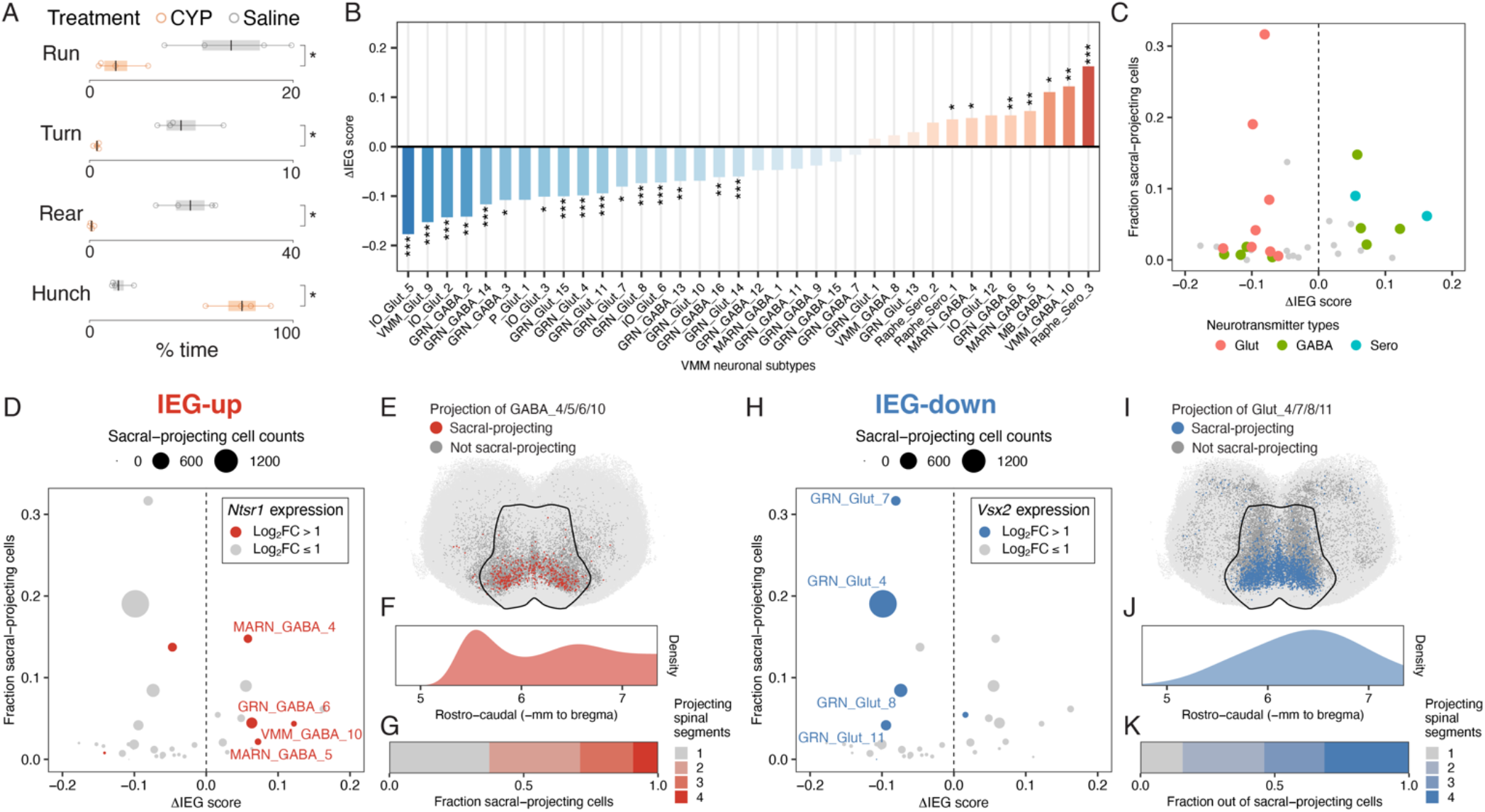
Cystitis-responsive VMM descending neurons. **(A)** Behavioral effect of CYP-induced cystitis: % time spent in behavioral zone occupancy, CYP vs saline, 30 min after treatment (n=4F, Wilcoxon signed-rank with class correction *p<0.05, Table S9) **(B)** Act-seq: change in IEG module score (ΔIEG, CYP − saline) for each VMM neuronal subtype, computed from 8 IEGs in the Xenium panel. *p < 0.05, **p < 0.01, ***p < 0.001; one-way ANOVA of IEG scores of individual Xenium cells, CYP vs saline (Table S9). **(C)** ΔIEG vs. fraction of neurons in each VMM neuronal subtype projecting to the sacral spinal cord. Subtypes significant for both ΔIEG (4B) and sacral spinal cord projections (Table S5) are colored by transmitter types, other VMM neuronal subtypes are colored gray. **(D)** *Ntsr1* expression (log2 fold change vs. other VMM neurons) in cystitis-modulated, sacral spinal-projecting subtypes. *Ntsr1*-high GABAergic subtypes with increased activity are labeled (MARN_GABA_4, GRN_GABA_6, VMM_GABA_10, MARN_GABA_5). **(E)** Neurons of the four *Ntsr1*-high GABAergic subtypes labeled in 4D shown in a coronal view of all Xenium sections overlaid; red, sacral spinal-projecting; dark gray, not sacral spinal-projecting; light gray, all other cells; black outline, VMM. **(F)** Smoothed rostro-caudal density of the sacral spinal-projecting neurons shown in 4E (−mm to bregma). **(G)** Fraction of *Ntsr1*-high sacral spinal-projecting neurons by the number of spinal segments they project to. **(H)** As 4D, for *Vsx2* in glutamatergic subtypes with decreased activity (GRN_Glut_7, GRN_Glut_4, GRN_Glut_8, GRN_Glut_11). **(I)** As 4E, for the four *Vsx2*-high glutamatergic subtypes labeled in 4H; blue, sacral spinal-projecting. **(J)** Smoothed rostro-caudal density of the sacral spinal-projecting neurons shown in 4I. **(K)** As 4G, for *Vsx2*-high sacral spinal-projecting neurons. Panels B, D, E, H and I use short subtype names; see Table S4 for full names.

Therefore, we hypothesized that GABAergic, sacral spinal-projecting VMM neurons with elevated IEG activity (IEG-up) could play a critical role in promoting cystitis behavior, while glutamatergic sacral spinal-projecting VMM neurons with diminished IEG activity (IEG-down) define populations that might dampen the cystitis phenotype. To specifically target these neuronal populations, we examined their gene expression profiles and identified *Ntsr1* and *Vsx2* as specific markers for each population. *Ntsr1* high expression (Log2FC > 1, FDR < 0.05) labeled all four GABAergic, sacral spinal-projecting IEG-up VMM neuronal subtypes (Fig. 4D), and 76.1% of *Ntsr1* high-expressing sacral spinal-projecting VMM neurons exhibited increased activity responding to CYP. Conversely, *Vsx2* high expression (Log2FC > 1, FDR < 0.05) labeled the top four glutamatergic, sacral spinal-projecting IEG-down VMM neuronal subtypes (Fig. 4H), and 97.7% of *Vsx2* high-expressing sacral spinal-projecting VMM neurons exhibited decreased activity in response to CYP. The spatial organization of these two molecularly distinct and projection-specific complementary neurons was restricted to the VMM, suggesting their potential role for descending modulation of bladder pain and function (*35, 46*) (Fig. 4E,F,I,J, S15H,I). Moreover, these populations send broad projections throughout the spinal cord, with 62.7% of *Ntsr1*-high expressing and 84.2% of *Vsx2*-high expressing sacral spinal-projecting neurons sending axonal collaterals to other spinal segments (Fig. 4G,K).

## Discussion

How the VMM, a broadly collateralized output system of the brainstem, coordinates sensory, autonomic, and motor processes across the body while retaining sufficient specificity to generate appropriate responses in individual organ systems has remained unclear. By integrating single-nucleus and spatial transcriptomics, multiplexed projection tracing with Projection-TAGs, and activity-dependent profiling, we define a multi-modal framework for VMM organization across the brain-body axis. Our results suggest that VMM output is neither globally diffused nor partitioned into rigid, organ-specific channels. Instead, VMM neuronal projections are defined based on both spatial distribution and molecularly defined cell types. Ascending and descending projections occupy distinct spatial boundaries and are largely segregated at the single-cell level, with descending neurons located within ventromedial territories and often collateralized across multiple spinal segments. Neurons sharing similar transcriptional identity also participate in distinct ascending or descending projections, demonstrating that molecular identity alone does not determine projection targets.

Bladder filling and voiding require integration of visceral sensory signals with parasympathetic, sympathetic, and somatic motor programs, which are under the descending control from the VMM and are profoundly altered during inflammatory states. During cystitis, in which bladder inflammation alters both visceral sensation and organ function, this organization becomes functionally apparent: opposing molecularly defined descending populations undergo reciprocal activity changes, and experimentally recreating these states is sufficient to jointly alter bladder sensation and micturition. Many cystitis-responsive VMM neuronal subtypes projected to the sacral spinal cord. Among them, *Ntsr1* marked predominantly GABAergic sacral spinal-projecting populations with increased IEG activity, whereas *Vsx2* marked glutamatergic sacral spinal-projecting populations showing prominent IEG activity decreases, thereby serving as genetic entry points into cystitis-responsive VMM neuronal ensembles rather than single transcriptionally homogeneous populations. Their anatomical distributions overlap territories historically associated with physiologically defined ON- and OFF-cells (*20, 50, 64*), suggesting a potential relationship to classical bidirectional control of nociception. However, given the involvement of the VMM in both nociceptive processing and pelvic organ regulation, these opposing activity changes may reflect a broader reorganization of descending control during cystitis. Notably, both populations exhibit extensive collateralization beyond the sacral spinal cord, raising the possibility that these neurons participate in coordinating somatic and visceral sensory processing across multiple spinal territories.Thus, two molecularly distinct projections with opposing cystitis-associated activity changes converge functionally on a common pathological phenotype: increased activity in one descending pathway or loss of activity in another is sufficient to shift bladder sensation and function together. We show *Ntsr1* labels broad VMM populations that showed elevated IEGs, including MARN_GABA_4, GRN_GABA_6, VMM_GABA_10, MARN_GABA_5, whereas *Vsx2* marked several VMM populations that showed decreased IEG activity following cystitis, which include GRN_Glut_7, GRN_Glut_4, GRN_Glut_8, GRN_Glut_11. Future studies will be required to further dissect these individual subtypes in determining if each population contributes distinctly to sensory and urodynamic phenotypes that we observed in this study.

Physiological studies have shown that VMM neurons are recruited in micturition and electrical stimulation of VMM can suppress bladder contractions (*35, 37, 45*). While these studies implicate a role in bladder control, the specific neuronal populations responsible for these effects are unknown. Our identification of molecularly distinct sacral spinal-projecting populations that undergo opposing activity changes during cystitis provides a framework for investigating the descending regulation of bladder sensation and function. Future work is needed in determining if these populations independently regulate sensory and autonomic components of bladder function or coordinate multiple aspects of bladder physiological state. Resolving their downstream spinal targets and activity dynamics during bladder filling and voiding will be particularly important for understanding how the VMM integrates visceral sensory processing with organ function.

Our dataset also provides unique insights into molecular organization of descending pain modulatory circuits. Prior work has linked μ-opioid receptor-responsive VMM neurons to be OFF cells which express BDNF whereas GABAergic ON cells have been implicated in pain facilitation and sensitization (*21, 23*). Our multi-modal atlas builds on this framework. Opioid receptors and other neuromodulatory receptors are expressed across transcriptionally distinct VMM populations, highlighting that cell-type classification based on neurotransmitter or receptor expression poorly captures the underlying cellular diversity, suggesting that the classical ON- and OFF-cell classification comprises molecularly distinct neuronal populations rather than just one homogenous cell type. Moreover, our Act-seq studies identified several candidate descending neurons that are recruited by cystitis that could take part in pain-facilitation or inhibition. The VMM cell-type-specific markers and their projection profiles described here will provide new genetic entry points for resolving the cellular substrates involved in bidirectional descending pain modulation. An additional insight revealed by our dataset is that several VMM subtypes form both ascending and descending projections. This organization suggests that VMM cell types participate in parallel circuits that influence spinal sensory and autonomic processing while independently engaging brain regions involved in behavioral and physiological state. The functional role of VMM cell types that project to the brain and spinal cord remains largely unexplored and represents an important direction for understanding how the VMM coordinates distributed brain-body functions.

Several limitations and questions remain. First, though the multi-modal medulla atlas provides a powerful resource, part of the Xenium panel was generated with genes curated from the VMM neuronal snRNA-seq data, so neuronal diversity in the dorsal medulla may be under-represented. In addition, Projection-TAGs do not resolve terminal architecture or postsynaptic partners, and labeling depends on injection spread and efficiency, so projection strength is best interpreted as a relative measure. The ventral-horn bias of reticular subtypes agrees with known reticulospinal projections (*5*) and is likely biological, whereas the stronger cervical and thoracic labeling may reflect less efficient retrograde labeling of longer projections, a genuine biological rostral bias, or both. Future work using anterograde tracing, projection-resolved recordings, synaptic mapping, such as MAPseq (*72*) or related single-neuron barcoding approaches (*73*), and single-neuron reconstructions (*74*) will be required to address collateral architecture and identify downstream synaptic partners of individual VMM subtypes. Nevertheless, our findings provide a framework for understanding how a historically diffuse brainstem network can exert selective yet coordinated influence across the body. Rather than relying on either rigid organ-specific channels or indiscriminate broadcasting, the VMM appears to organize brain-body communication through molecularly and spatially defined populations with characteristic patterns of collateralization whose recruitment can coordinate distributed bodily processes according to physiological state.

## Methods

### Animals

All experiments were conducted in accordance with the National Institute of Health guidelines and with the approval from the Animal Care and Use Committee of Washington University School of Medicine. Mice were housed on a 12-h light-dark cycle (6:00 a.m. to 6:00 p.m.) and were allowed free access to food and water. All animals were bred onto C57BL/6J background, and no more than five animals were housed per cage. Homozygous Vgat-ires-Cre (Jax# 016962), Vglut2-ires-Cre (Jax# 016963) were used. Experimenters were blind to treatment and genotype. All transcriptional profiling and behavioral experiments were performed on 12-15 week-old mice.

### Sex considerations

For the atlas, four male and four female mice were used for Xenium and seven male and seven female samples were used for snRNA-seq. Male and female samples were balanced for Projection-TAG groups and treatments. Cell-type composition did not differ detectably between male and female animals at both the ABC-class level (p = 0.91, permutation test) and the subtype level (p = 0.58, permutation test). Gene expression profiles between male and female samples were highly correlated at r = 0.997 in the Xenium panel and r = 0.997 in the snRNA-seq data, and the between-sex correlation was indistinguishable from the correlation between animals of the same sex (Xenium 0.987 vs 0.987; snRNA-seq 0.920 vs 0.904). Genes associated with sex chromosomes: *Xist*, *Eif2s3y*, *Uty*, *Ddx3y*, *Kdm5d* and *Tsix* were the six most divergent genes. These analyses established the absence of a detectable sex difference in the atlas, and male and female animals were therefore pooled for all subsequent analyses.

### Viral constructs

AAV2retro expressing Sun1-GFP and Projection-TAGs used in this study were generated in a previous study (*48*), with a viral titer between 2 – 6×10^13^ viral genome copies/mL. The Projection-TAG plasmids are available on Addgene: https://www.addgene.org/browse/article/28247961/. AAV2rg-EF1a-DIO-FLPo, 7×10^12^ viral genome copies/mL, Addgene#87306, AAVDJ-hSyn-FLEX-mGFP-2A-Synaptophysin-mRuby, ∼7×10^12^ viral genome copies/mL, Addgene #71760.

### Stereotaxic surgeries

Stereotaxic surgery procedure was performed following those previously described (*48, 75*). Mice were given a single subcutaneous injection of 0.5 mL 0.9% sterile sodium chloride and Buprenorphine-SR one hour prior to the surgery. Mice were anesthetized with 1.5−2% isoflurane in an induction chamber, and then maintained using 2% isoflurane while on the stereotactic frame (RWD Life Science). All injections were made using a Nanoject II auto injector (Drummond) with a glass microelectrode at a rate of 1 nl/s, and the needle was held in place for 10 min prior to needle withdrawal. Needles were changed between different injections to avoid cross-contamination.

All injections were made into the left hemispheres of the brain and spinal cord, except for the SDH (DGC) injection. CDH, CVH, TDH, and TVH injections were performed at week 0, followed by LDH, LVH, SDH(DGC), and SVH injections at week 2, and ended with brain injections into MD, ZI, PF, PAG, and B/LC at week 3.

### Spinal cord injections

Stereotaxic viral injections were performed to deliver Projection-TAG viruses to the left side of cervical, thoracic, lumbar, and sacral regions of the spinal cord, except for SDH (DGC). Injections were performed in two surgical sessions. Cervical and thoracic injections were performed during the first session, followed by a 1-week recovery period before lumbar and sacral injections during the second session. The surgical site was shaved and disinfected, and a midline incision was made over the target region. Mice were positioned in a stereotaxic frame (RWD), and the vertebral column was stabilized using vertebral clamps. All lateral coordinates were measured relative to the midline blood vessel, and injection depths were measured from the spinal cord surface. A pulled glass micropipette connected to a Nanoject injector (Drummond) was positioned 0.1 mm lateral to the artery on the left side and inserted at a 10° angle to a depth of 0.54 – 0.57 mm, adjusted according to mouse age. At each injection site, 300 nL of viral suspension was delivered.

For cervical injections, the C5 vertebra was stabilized, and injections were performed through the C5 – C6 intervertebral space. CDH injections were placed 0.5 mm lateral to the midline vessel at a depth of 0.20 mm, whereas CVH injections were placed 0.6 mm lateral at a depth of 1.00 mm. For thoracic injections, the T9 vertebra was stabilized to access the T11 – T12 spinal cord segments. TDH and TVH injections were placed 0.4 mm lateral to the midline vessel at depths of 0.20 and 0.90 mm, respectively. For lumbar injections, the T13 vertebra was stabilized to access the L3 – L4 spinal cord segments through an intervertebral space. LDH injections were placed 0.5 mm lateral to the midline vessel at a depth of 0.20 mm, whereas LVH injections were placed 0.6 mm lateral at a depth of 1.00 mm. SDH (DGC) injections targeted the dorsal gray commissure (DGC), the T13 vertebra was stabilized, and a laminectomy was performed by carefully removing the overlying vertebral bone with a microdrill to expose the L6 – S1 spinal cord segments. The posterior spinal artery served as the reference landmark. SDH injection site was targeted to the DGC at a 10° angle, 0.1mm lateral to the midline at a depth of 0.51 – 0.53 mm depending on animal weight. For SVH injections, the injection site was located 0.5 mm lateral to the midline vessel at a depth of 1.00 mm. For behavioral experiments targeting VMM→SC pathways, retrograde AAV expressing Cre-dependent FlpO was injected into the DGC as described above, and 3 x 150 nL injections were performed every 0.65mm A/P to cover the L6-S1 spinal cord segments.

### Brain injections

In mice that received Projection-TAG injections into the DH of the cervical, thoracic, lumbar, and sacral spinal cord mentioned above, Projection-TAG viruses were injected into five brain targets in the left hemisphere two weeks after the spinal injections. The following coordinates were used relative to Bregma: MD (anterior-posterior [AP] - 1.34 mm, medial-lateral [ML] −0.33 mm, dorsal-ventral [DV] −3.1 mm, 200 nL), ZI (AP −1.5 mm, ML −1 mm, DV −4.5 mm, 300 nL), PF (AP −2.2 mm, ML −0.75 mm, DV −3.62 mm, 200 nL), PAG (AP −4.78 mm, ML - 0.5 mm, DV −2.78 mm, 200 nL), and B/LC (AP −5.4 mm, ML −0.65 mm, DV −3.65 mm, 200 nL). A small midline dorsal incision was performed to expose the skull. After leveling the head relative to the stereotaxic frame, the specified injection coordinates were used to mark the locations on the skull, and a small hole (0.5 mm diameter drill) was drilled for each. After each surgery, the surgery site was sutured, and mice recovered from anesthesia on a heating pad and then returned to their home cage. Pre- and post-operative care was given according to the protocol.

For behavioral experiments targeting VMM→SC pathways, AAV2retro expressing Cre-dependent FlpO was injected into the DGC as mentioned above in either Ntsr1-Cre or Vsx2-Cre mice. Mice were allowed 10 days after spinal cord surgery to recover. Subsequently, FlpO-dependent AAV1 expressing Gi- or Gq-DREADD constructs were injected. Stereotaxic brain surgery was performed as described above, and targeted to VMM (AP −6.2, ML 0.0, DV −5.95, 200nL).

### Mouse model of cystitis

Mice were handled and acclimated for 3 - 7 days prior to the experiment. Mice were administered an intraperitoneal injection of either cyclophosphamide (Sigma-Aldrich, dissolved and diluted to 40 mg/mL in 0.9% sodium chloride) with a dose of 200 mg/kg or saline with approximately the same volume as CYP. Animals were returned and monitored in their home cage. Animals were perfused for snRNA-seq and Xenium experiments 30 minutes after the CYP or saline treatment, a time point our previous study has shown to induce significant pain-like behaviors and IEG induction in other brain regions (*48, 76*). Spontaneous behaviors were recorded 30 minutes, 90 minutes, and 24 hours after the treatment.

### snRNA-seq

#### Tissue collection

Animals were anesthetized with ketamine cocktail, and perfused with ice-cold NMDG-based cutting solution (NMDG 93 mM, KCl 2.5 mM, NaH2PO4 1.25 mM, NaHCO3 30 mM, HEPES 20 mM, Glucose 25 mM, Ascorbic acid 5 mM, Tiourea 2 mM, Sodium Pyruvate 3 mM, MgSO4 10 mM, CaCl2 0.5 mM, N-acetylcysteine 12 mM; pH adjusted to 7.3 with 12 N HCl, and bubbled with 95% O2 and 5% CO2). The brain was dissected and submerged in ice-cold NMDG-based cutting solution and sliced coronally into sections with 400 µm thickness using a Compresstome (Precisionary, VF-210-0Z). VMM samples were micro-dissected under a microscope (Fig. S4) and collected into a nucleus-free centrifuge tube placed on dry ice. Samples were stored at −80 °C for long-term storage.

#### Single-nuclei isolation

Nuclear extraction was performed with density gradient centrifugation according to the protocol described previously (*48*). Samples were moved from −80 °C and thawed on ice for 2 min. Tissues were transferred to a dounce homogenizer (MilliporeSigma, D8938-1SET) in homogenization buffer [0.25 M sucrose, 25 mM KCl, 5 mM MgCl2, 10 mM tris-HCl (pH 8.0), actinomycin (5 μg/ml), 1% bovine serum albumin (BSA), and RNase inhibitor (0.08 U/μl), and 0.01% NP40] on ice. The samples were homogenized for 10 strokes with the loose pestle in a total volume of 1 ml, followed by 10 additional strokes with the tight pestle. The tissue homogenate was then passed through a 50-μm filter and diluted 1:1 with working solution [50% iodixanol, 25 mM KCl, 5 mM MgCl2, and 10 mM tris-HCl (pH 8.0)]. Nuclei were layered onto an iodixanol gradient after homogenization and ultracentrifuged. After ultracentrifugation, nuclei were collected between the 30 and 40% iodixanol layers and diluted with resuspension buffer [1× phosphate-buffered saline (PBS) with 1% BSA, and RNase inhibitor (0.08 U/μl)]. The nuclei were centrifuged at 500g for 10 min at 4°C and resuspended in resuspension buffer with 7-Aminoactinomycin D (7-AAD, 5 ng/μl).

#### Library preparation and sequencing

Nuclei were counted using a hemocytometer and diluted to the concentration that targets 10,000 nuclei recovery for Chromium Single Cell Gene Expression 3’ (10X Genomics) V3.1 assay and 20,000 nuclei recovery for V4 assay. Nuclei were processed according to the manufacturer’s manual. The libraries were sequenced on a NovaSeq6000 or NovaSeq X Plus (Illumina) with 150 cycles each for Read1 and Read2, targeting 50,000 paired reads/nucleus. Raw sequencing data from individual libraries were processed and mapped to a custom reference genome using 10X Genomics cellranger-v6.1 for V3.1 assay or cellranger-v9.0 for V4 assay. The custom reference genome was generated by adding Sun1-GFP and Projection-TAG sequences to GRCm38 reference genome. A total of 18 snRNA-seq libraries were generated from 14 biological samples (including six samples each pooled from five naive mice of the same sex, four samples each from a single mouse received Projection-TAG injections and treated with CYP, and four samples each from a single mouse received Projection-TAG injections and treated with saline, Table S1).

### Xenium

#### Tissue section preparation

Animals were anesthetized with ketamine cocktail, and perfused with DEPC-PBS followed by 4% DEPC-PFA. Brain and spinal cord tissues were dissected and incubated in 4% DEPC-PFA at 4 °C for 6−8 h, followed by incubation in 30% sucrose in 1X DEPC-PBS at 4 °C for 24−48 h until they sank to the bottom of the tube. Tissues were then embedded in OCT. To prepare sections for Xenium, hindbrain tissues were sliced with 10 µm thickness using a cryostat (Leica). To maximize the number of sections that could be mounted within the Xenium capture area, tissue regions not containing the VMM were trimmed prior to sectioning. Horizontal cuts were made to remove approximately 1 mm of dorsal tissue from sections, primarily rostral sections. To unambiguously distinguish the left and right hemispheres, vertical cuts were made to remove approximately 1 mm of tissue from the right side. Both cuts were made by scoring nicks into the OCT block before cryosectioning. Tissue sections were collected in 1X DEPC-PBS and photobleached in 1X DEPC-PBS with 24 mM NaOH and 4.5% H2O2 by exposing under the UV light (27 total watts, OPPSK) for 30 min at room temperature. Sections were immediately rinsed with DEPC-PBS and mounted on Xenium slides. Sections spanning bregma range −4.7 to −7.4 mm were collected, and 8 – 13 sections per animal spacing about 200 – 250 µm apart were mounted on Xenium slides. Slides were stored at −80 °C for less than one month before proceeding to Xenium spatial transcriptomics assay. To confirm Projection-TAG injections, forebrain, midbrain, and spinal tissues from mice prepared for Xenium containing the target regions of injection were sliced with 30 µm thickness. Projection-TAG expression was evaluated using HCR RNA-FISH described below. Only animals displaying GFP and corresponding Projection-TAG expression in every injection site were used in the Xenium assay.

#### Xenium assay

Xenium slides were processed according to the manufacturer’s manual, using Xenium In Situ Gene Expression assay (10X Genomics) with Xenium Mouse Brain Gene Expression Panel (247 genes) and an add-on custom panel including 85 VMM neuronal subtype marker genes obtained from preliminary analysis of snRNA-seq data and 15 Projection-TAG features (Table S2). Xenium Cell Segmentation Add-on Kit was applied to the experiment. Initial segmentation was obtained by running Xenium onboard analysis with instrument software v3.1.0.0 and post-run Xenium-ranger v3.1.0.4. To maximize the capture rate and accuracy of all cell types, initial segmentation was evaluated in Cellpose (*77*), and poorly segmented and unsegmented cells were manually updated based on Xenium multi-modal staining images. Manual segmentation update was carried out by at least three lab members for each Xenium section to minimize operational biases. Overall, 1.68 million cell masks were examined, and 63,321 masks were manually updated. Data quantification was performed with the updated segmentation by running Xenium-ranger v3.1.0.4. A total of 78 medulla sections from eight mice were assayed on two Xenium runs. Eight mice included four mice received Projection-TAG injections and treated with CYP, and four mice received Projection-TAG injections and treated with saline (Table S1).

### Anatomical analysis for Xenium data

#### Atlas registration

Xenium sections were registered to the Allen Mouse Brain Common Coordinate Framework v3 (CCFv3) to assign each cell an atlas coordinate [x,y,z] and a region annotation. For each Xenium section, the best-matching coronal z-plane in the CCFv3 reference volume was identified based on tissue morphology, and [z] coordinate of the plane was assigned to all cells on the matched section. For each section, the Xenium morphology image set was aligned to the corresponding atlas image using BigWarp (*78*), applying a morphology landmark-based thin-plate spline transformation defined by 5 – 10 manually placed anatomical fiducials per section (e.g., the fourth ventricle, central canal, midline, pyramidal tract, and outer tissue boundary). Z-plane selection and alignment were carried out by at least three lab members for each Xenium section to minimize operational biases. The resulting transformation was applied to the centroid coordinates of every segmented cell, yielding CCFv3 coordinates [x, y] and a corresponding structure annotation for each individual cell. Cells residing outside of the tissue sections, overlapping with folding tissues, or assigned to cerebellum structures were excluded from the analysis.

#### Registration accuracy

To assess registration quality independently of the atlas itself, we compared the anatomical annotation to unsupervised spatial clustering of the same tissue. To define tissue domains independently of the atlas, neuronal cells defined by transcriptional analysis were clustered on the composition of their local neighborhoods rather than on their own expression alone. For each cell, 30 nearest neighboring cells were identified from the registered [x, y, z] centroid coordinates, and a neighborhood composition vector was constructed as the frequency of each neuronal subtype among those neighbors. Cells were clustered using k-nearest-neighbor graph construction followed by Leiden/Louvain community detection. Clustering was performed jointly across all sections and animals so that a common set of spatial clusters was defined for the cohort, and each cluster therefore represents a recurrent local cellular niche rather than a section- or animal-specific structure. Importantly, spatial clustering used only cell-type identity and spatial proximity; no atlas annotation was provided at any stage, so the resulting domains constitute an atlas-independent partition of the tissue against which registration accuracy could be evaluated. Cells and atlas annotations were binned onto a common 20 × 20 µm lattice, and each bin was assigned the majority spatial cluster and majority atlas structure, respectively. Chance levels were established by permuting spatial cluster labels within each section (n = 1,000 permutations). Agreement between atlas regions and spatial domains was 0.56 ± 0.05 per section (mean ± SD, n = 78 sections), well above the chance level of 0.39 (permutation test, p < 0.001), and did not differ across animals (one-way ANOVA, F(7, 70) = 1.24, p = 0.29), indicating consistent registration quality across animals (Fig. S4E,F).

#### Definition of the VMM and VMM subtypes

The VMM was defined as a contiguous set of CCFv3 structures spanning the medial reticular formation (including the gigantocellular reticular nucleus [GRN], magnocellular reticular nucleus [MARN], ventral medullary reticular nucleus [MDRNv]), the caudal raphe (including raphe magnus [RM], raphe obscurus [RO], raphe pallidus [RPA]), and the adjacent inferior olive (IO). This set was chosen to encompass the nuclei classically implicated in descending modulation of nociception, together with the IO as an anatomically adjacent but functionally distinct reference region. Rostro-caudally, the VMM was sampled from bregma −4.7 to −7.4 mm. For visualization purposes only, a smoothed VMM boundary was generated by connecting the outer edges of the constituent regions with smoothed line segments; all analyses used the per-cell atlas annotations rather than this outline.

Because most medullary subtypes are distributed across multiple medullary regions, a transcriptional subtype, defined in the transcriptional analysis section below, was considered present in the VMM only if the mean fraction of its cells across animals located in the seven VMM regions exceeded 5% across Xenium animals and the total number of its cells located in the VMM across Xenium animals exceeded 100. Subtypes failing either criterion were retained in the atlas but excluded from VMM-specific analyses. VMM-present neuronal subtypes were assigned to each VMM region based on hierarchical clustering of fraction of cells in each VMM region (Fig. S10A).

### Transcriptional analysis

#### snRNA-seq data quality control

The gene-cell count matrices from all snRNA-seq libraries were concatenated using R (V4.4.1) package Seurat (V5.1.0)(*79*). Nuclei containing at least 500 unique genes, less than 15,000 transcripts, and fewer than 5% of the counts deriving from mitochondrial genes were included. Raw counts were scaled to 10,000 transcripts per nucleus and log-transformed using NormalizeData() function to control the sequencing depth between nuclei. Counts were centered and scaled for each gene using ScaleData() function. Highly variable genes were identified using FindVariableFeatures(), and the top 20 principal components were retrieved with RunPCA() using default parameters. For dimension reduction and visualization, Uniform Manifold Approximation and Projection (UMAP) coordinates were calculated using RunUMAP(). Nuclei clustering was performed using FindClusters() based on the variable features from the top 20 principal components, with the resolution set at 0.6. Doublet or low-quality cells were identified and excluded if they were assigned to a cluster that had more than three mitochondrial genes identified among top 20 marker genes (sorted by log2FC) and/or identified as doublets using R package DoubletFinder with doublet expectation rate at 5% (*80*).

#### Xenium data quality control

The gene-cell count matrices for all endogenous genes (Projection-TAGs excluded) and atlas coordinate [x,y,z] from xenium cells were loaded into Python (V3.12.9) using packages scanpy (V1.11.5) and squidpy (V1.6.5) (*81, 82*). Cells containing at least 30 transcripts and registered to the atlas were included. Using default parameters, counts were normalized using scanpy.pp.normalize_total() and log-transformed with sc.pp.log1p(). Principal component analysis was performed with scanpy.pp.pca() and UMAP coordinates were computed with scanpy.tl.umap(). Doublet cells were identified and excluded by running scanpy.pp.scrublet(). Cells were clustered on this graph using the Leiden algorithm scanpy.tl.leiden() with default resolution at 1.

#### Data integration, clustering, and annotation

In total, 311,882 snRNA-seq nuclei and 1,055,505 Xenium cells passed the initial quality control. The snRNA-seq and Xenium data were integrated using the shared 332 endogenous genes, Projection-TAG features excluded, present in both the Xenium panel and the snRNA-seq data. Integration was performed in Seurat using reciprocal PCA with FindIntegrationAnchors(reduction = “rpca”) using the top 20 dimensions, and a corrected expression space was computed with IntegrateData(). Principal component analysis, shared-nearest-neighbor graph construction, and clustering were then performed on the integrated space with resolution at 1.2, and joint UMAP coordinates were computed for visualization. Xenium cells and snRNA-seq nuclei were separately mapped to Allen 10x Whole mouse brain taxonomy (CCN20230722) with whole transcriptome data using MapMyCells python script (*83*).

Clusters were initially evaluated based on the expression of canonical markers for each major cell population. Neuronal cells were classified based on neurotransmitter types: Glutamatergic (Glut): *Slc17a6*, *Slc17a7*, or *Slc17a8*, GABAergic (GABA): *Gad1* and *Gad2*, Serotonergic (Sero): *Slc6a4*, and Cholinergic (Chol): *Chat*. Non-neuronal cells were classified into the following populations: Astrocyte (Astro) and Ependymal (Epen): *Aqp4*, *Gfap* and *Trp73*, Immune: *Cd53* and *Laptm5*, Oligodendrocyte (Oligo) and Oligodendrocyte precursor cell (OPC): *Gjc3*, *Sox10*, and *Opalin*, and Vascular: *Cldn5* and *Dcn*.

Clusters with strong neuronal marker expression and little to no non-neuronal marker gene expression were selected and proceeded to the neuronal cell sub-clustering. Integration and clusters were repeated as previously mentioned. Doublet cells were identified and excluded if they were assigned to a non-neuronal cell type based on MapMyCells or assigned to a cluster with strong non-neuronal marker expression. Clustering and doublet cell exclusion were repeated three times until no doublet clusters remained. We next further subclustered each cluster co-expressing Glut and GABA markers and removed subclusters co-expressing both markers. To annotate the neuronal clusters, we implemented a three-layered annotation scheme. An ABC class label was assigned to each cluster based on the most prevalent ABC class defined above. A cell type based on the neurotransmitter type was assigned to each cluster, and a subtype label was given with the following nomenclature [ABC class]_[rank based on VMM prevalence within each ABC class](Fig. S5A). VMM neuronal subtypes were further annotated based on their VMM region assignment and marker genes (Fig. S10A,C). In total, 345,518 high-quality neuronal cells were included in the atlas, including 283,818 Xenium cells and 61,700 snRNA-seq nuclei. They were classified into 77 neuronal subtypes, of which 36 are VMM neuronal subtypes.

Clusters with strong non-neuronal marker expression and little to no neuronal marker gene expression were selected and proceeded to the non-neuronal cell sub-clustering. Integration and clusters were repeated as previously mentioned. Doublet cells were identified and excluded if they were 1). assigned to a neuronal ABC class based on MapMyCells, 2). assigned to a cluster with strong neuronal marker expression, or 3). assigned to a cluster with marker gene expression from multiple non-neuronal cell populations described above. Clustering and doublet cell exclusion were repeated five times until no doublet clusters remained. We implemented a three-layered annotation scheme for non-neuronal clusters. An ABC class label was assigned to each cluster based on the most prevalent ABC class. A cell type label was given based on the cell type marker genes previously described (Fig. S7B). A subtype label was given with the following nomenclature [Celltype]_[rank based on VMM prevalence within each celltype]. In total, 591,789 high-quality non-neuronal cells were included in the atlas, including 430,380 Xenium cells and 161,409 snRNA-seq nuclei. They were classified into 27 non-neuronal subtypes, of which 23 are VMM non-neuronal subtypes.

After subclustering, the annotated neuronal and non-neuronal cells from both platforms were merged and re-integrated by platform with reciprocal PCA (FindIntegrationAnchors(reduction = “rpca”) and IntegrateData(), top 20 dimensions) to generate the final atlas of 937,307 cells, and joint UMAP coordinates were computed from the integrated space for visualization.

#### Differential expression analysis

To identify marker genes for each subtype, FindAllMarkers() in Seurat was run comparing nuclei in one subtype to all other nuclei of the neuronal or non-neuronal cells in the integrated snRNA-seq and Xenium data. Additional marker genes for each subtype were identified using FindAllMarkers() comparing nuclei in one subtype to all other neuronal nuclei of the neuronal or non-neuronal cells in the snRNA-seq whole transcriptome data. Genes with expression in at least 5% of the cells and FDR < 0.05 for each subtype were reported.

To identify differentially expressed genes associated with cystitis, differential expression analysis was performed on pseudobulk data to control variations across animals. Specifically, pseudobulk counts for each subtype were generated by aggregating counts from nuclei of the same biological sample using AggregateExpression() in Seurat. Differential expression analysis was done using DESeq2 (V1.44.0) in R by comparing counts between CYP-treated animals and saline-treated animals. Genes with minimal counts > 10, Log2FC > 0.5 in either direction, and FDR < 0.05 for each subtype were reported.

#### Act-seq

To identify subtypes that are regulated by cystitis, we retrieved a list of 139 IEGs previously described (*84*). We calculated the IEG scores for individual Xenium cells using AddModuleScore() in Seurat based on the expression of 8 IEGs present in the gene panel. We calculated the IEG scores for individual snRNA-seq nuclei using AddModuleScore() in Seurat based on the expression of 137 IEGs expressed in the snRNA-seq data.

### Projection-TAG analysis

To study the projection pattern of VMM, we assigned the projection targets to individual Xenium cells and snRNA-seq nuclei based on the expression of Projection-TAGs. First, a Projection-TAG × cell matrix was generated from the raw counts for each animal. A projection target was assigned to a cell/nucleus if that it expresses the Projection-TAG (> 0 UMIs) injected into that target, and each cell/nucleus was evaluated for every projection target traced in the animal. Of note, a cell/nucleus can be assigned multiple projection targets if it expresses multiple Projection-TAGs.

While we screened for GFP and Projection-TAG expression in the injection sites prior to the Xenium assay previously described, a suboptimal injection may lead to underestimation of projection strength. Therefore, we evaluated the Projection-TAG expression for each projection target in each Xenium animal and excluded the animals whose fraction of Projection-TAG expression for a given projection target is lower than 1.5 standard deviations away from the average fraction of Projection-TAG expression across all Xenium animals in that projection target group. Two animals (ST-F1 and ST-F3, 0.24% and 0.37%, compared to 3.34 ± 2.01% for other animals) were excluded from CDH analysis, and two animals (ST-M4, ST-F3, 0.05% each compared to 2.49 ± 0.94% for other animals) were excluded from TDH analysis. Animals not receiving injection in a projection target were also excluded from the quantification of that projection target.

To estimate the false positive rate of Projection-TAG expression due to technical considerations, such as ambient transcript contamination, imperfect cell segmentation, and optical/decoding noise, we evaluated whether the TAG⁺ rate in neuronal cells exceeded two independent background estimates. The first background was non-neuronal cells, which are not expected to project: for each animal and target, the fraction of TAG⁺ non-neuronal cells provided an estimate of contamination arising from segmentation spillover and ambient RNA. The second background was unused Projection-TAGs — TAGs not injected in a given animal — quantified within the same neuronal cells, providing a per-cell estimate of the nonspecific detection rate that is independent of any true projection signal. Significant projection was defined as Projection-TAG expression exceeding both background estimates significantly (p <0.05, BH-adjusted, one-sided paired t-test) in each projection target and each neuronal subtype, and projection strength was shown as fraction of TAG+ cells. Projection collaterals were quantified from cells assigned to two or more projection targets. For pairwise collaterals, the fraction of neurons labeled for target 1 that were also labeled for target 2 was computed for each ordered pair of the 13 targets, either across all neurons or within a neuronal subtype. Co-labeling was compared with that expected if the two TAGs labeled neurons independently using a one-sided hypergeometric test, with all neurons of the group with Projection-TAG data as the background, and p-values were Bonferroni-adjusted for the 169 pairs of the 13 × 13 matrix; pairs with adjusted p < 0.05 in which more than 2% of target-1 neurons were co-labeled were considered collaterals. Projection strength and collaterals for each neuronal subtype were reported in Table S5.

While Projection-TAG expression in both Xenium and snRNA-seq was significantly higher than the backgrounds, and highly correlated (Pearson’s r = 0.8 ± 0.3 across 59 subtypes with ≥50 cells on each platform), Projection-TAGs were expressed in 3.7 ± 2.2% of neurons in the snRNA-seq, compared to 10 ± 2% of neurons in the Xenium data. To better represent the projection strength of individual neuronal subtypes, Projection-TAG analysis reported in this study was based on the Xenium data. To minimize the effects of technical variations from individual animals on the quantification of the projection strength, the fraction of TAG+ cells shown in all figures were averaged across Xenium animals.

### Behavioral experiments and analyses

#### Spontaneous behavior

For unbiased and unsupervised analysis of mouse behavior, mice were acclimated over 2 sessions to a 30cm diameter glass cylinder with a clean filter paper floor and surrounded by 1 top-down and 3 side cameras (e3Vision, White Matter LLC). Cameras were locked in place then calibrated using Label3D(*85*) native MultiCameraCalibration() functions prior to any recording with a 6×8 ChArUco grid for intrinsic undistortion then a custom-built 15×15×10cm (LxWxH) L-frame for extrinsic world position alignment. Before all recordings, the z=0 plane was calibrated as the surface of the underlying optical table (Thorlabs) using an automated tap-detection algorithm with two pins (1.3 and 5.0cm) as ground truth z-heights. Mice were placed in the apparatus 10 minutes after saline or DCZ injection and allowed 10 minutes for acclimation before recording. All cameras were synchronized each frame with a 60FPS triggered shutter and recorded across all cameras for 10 minutes each.

### Histological experiments

#### HCR RNA-FISH

HCR (hybridization chain reaction) v3.0 probes, amplifiers, and reagents (Molecular Instruments) were used to visualize Projection-TAG expression in the injection sites, according to the manual of HCR RNA-FISH with minor modifications. For hybridization, samples were equilibrated in hybridization buffer for 30 min at 37 °C and hybridized with probe sets (20 nM each probe) in hybridization buffer overnight at 37 °C. Samples were washed in probe wash buffer and gradually switched to 5×SSCT (5×SSC, 0.1%Tween-20) at 37 °C. HCR was carried out at room temperature. Samples were equilibrated in amplification buffer for 30 min, and the amplifier hairpins (conjugated to Alexa-488, Alexa-546, Alexa-647, and/or Cyanine 7) were heated to 95 °C and snap-cooled in a dark drawer for 30 min. Hairpins were then mixed and diluted to 0.6 nM each hairpin in amplification buffer before incubated with samples overnight. Samples were washed with 5×SSCT for a total of three times and imaged in 2×SSCT with DAPI. RNA-FISH slides were imaged using a 20X objective on a confocal microscope.

### Statistical analysis and visualization

Statistical analyses, including the sample size and p-values for each experiment, are noted in the figure legends or Table S9. Statistics and visualization were performed using R (V4.4.1). Student’s t-tests, ANOVA tests, and post-hoc Tukey HSD t-tests were performed using the R package stats (V4.4.1) and Python . Hypergeometric tests were used to test the significance of the overlap between two groups by calling phyper() function also in the R package stats (V4.4.1). Plots were generated using R packages Seurat (V5.1.0), Signac (V1.13.0), ggplot2 (V3.5.1), and gplots (V3.1.3), and Python packages Matplotlib (V3.10.9).

### NIH Rights Statement

This manuscript is the result of funding in whole or in part by the National Institutes of Health (NIH). It is subject to the NIH Public Access Policy. Through acceptance of this federal funding, NIH has been given a right to make this manuscript publicly available in PubMed Central upon the Official Date of Publication, as defined by NIH.

## Acknowledgements

This work was funded by the Urology Care Foundation Research Scholars Award to YZ. Takeda Science Foundation Postdoctoral Scholarship to MK. NIDDK Career Development award (K01 DK115634), NIDDK R01DK128475, R01DK139386, R01DK140445 and NIDA R01DA056829 to VKS. We thank the past and present members of the Samineni lab for their helpful comments. We thank the thesis committee of L.Y., including Drs. Timthy Holy, Martha Bagnall, Jordan McCall, Robert Gereau, and Allan Basbaum, for their discussion and constructive feedback. We thank the Flow Cytometry & Fluorescence Activated Cell Sorting Core in the Department of Pathology and Immunology at Washington University School of Medicine for help with FACS. We thank the Genome Technology Access Center (GTAC) at McDonnell Genome Institute at Washington University School of Medicine for help with snRNA-seq library construction and sequencing, as well as performing Xenium assays. GTAC is partially supported by NCI Cancer Center Support Grant #P30 CA91842 to the Siteman Cancer Center from the National Center for Research Resources (NCRR), a component of the National Institutes of Health (NIH), and NIH Roadmap for Medical Research. We thank the Washington University Center for Cellular Imaging (WUCCI) for their assistance in performing tissue clearing and lightsheet imaging. During the preparation of this work, the authors used ChatGPT for copy editing the manuscript and Claude for debugging the code that was used in the data analysis.

## Author contributions

L.Y., H.G., F.L., and V.K.S. designed the experiments in this study. F.L., Y.Z., M.K. performed surgeries for Projection-TAG labeling. L.Y., F.L., Y.Z., M.K., T.O, H.H., N.H., A.A., and M.R.H. treated the animals and collected the tissues for snRNA-seq and Xenium assays. L.Y., Z.L., J.Z., and R.T. processed and analyzed the Xenium data. L.Y. analyzed the snRNA-seq data and performed the integration and Act-seq. H.G. performed the animal behavioral assays and analyzed the data with feedback from V.K.S. and L.Y.. R.T., H.G., and L.Y. performed the histological experiments. L.Y., H.G. and V.K.S. wrote the manuscript with feedback from all authors. Z.L. and L.Y. developed the atlas website.

## Data and code availability

Raw and processed snRNA-seq data and processed Xenium data generated in this study will be made available on Gene Expression Omnibus (GEO) upon publication. Codes generated in this study will be available on GitHub. Kinematic analysis used Label3D (https://github.com/diegoaldarondo/Label3D) for training, DANNCE (https://github.com/spoonsso/dannce) for COM and skeleton predictions, then CAPTURE/SocialMapper. (https://github.com/uklibaite/SocialMapper) wavelet-based t-SNE embeddings. Keypoint-MoSeq was used to identify behavioral transitions (https://github.com/dattalab/keypoint-moseq).

## List of Supplementary Figures, Tables, and Movies

Table S1. Sample and library information for Xenium and snRNA-seq

Table S2. Xenium gene panel

Table S3. Atlas region information

Table S4. Subtype information

Table S5. Subtype projections

Table S6. VMM neuronal subtype marker genes

Table S7. Neuromodulatory gene list

Table S8. Differentially expressed genes after CYP treatment

Table S9. Statistical tests and stats

Movie S1. Light-sheet of the VMM glutamatergic projections

Movie S2. Light-sheet of the VMM GABAergic projections

---

**Fig. S1.**
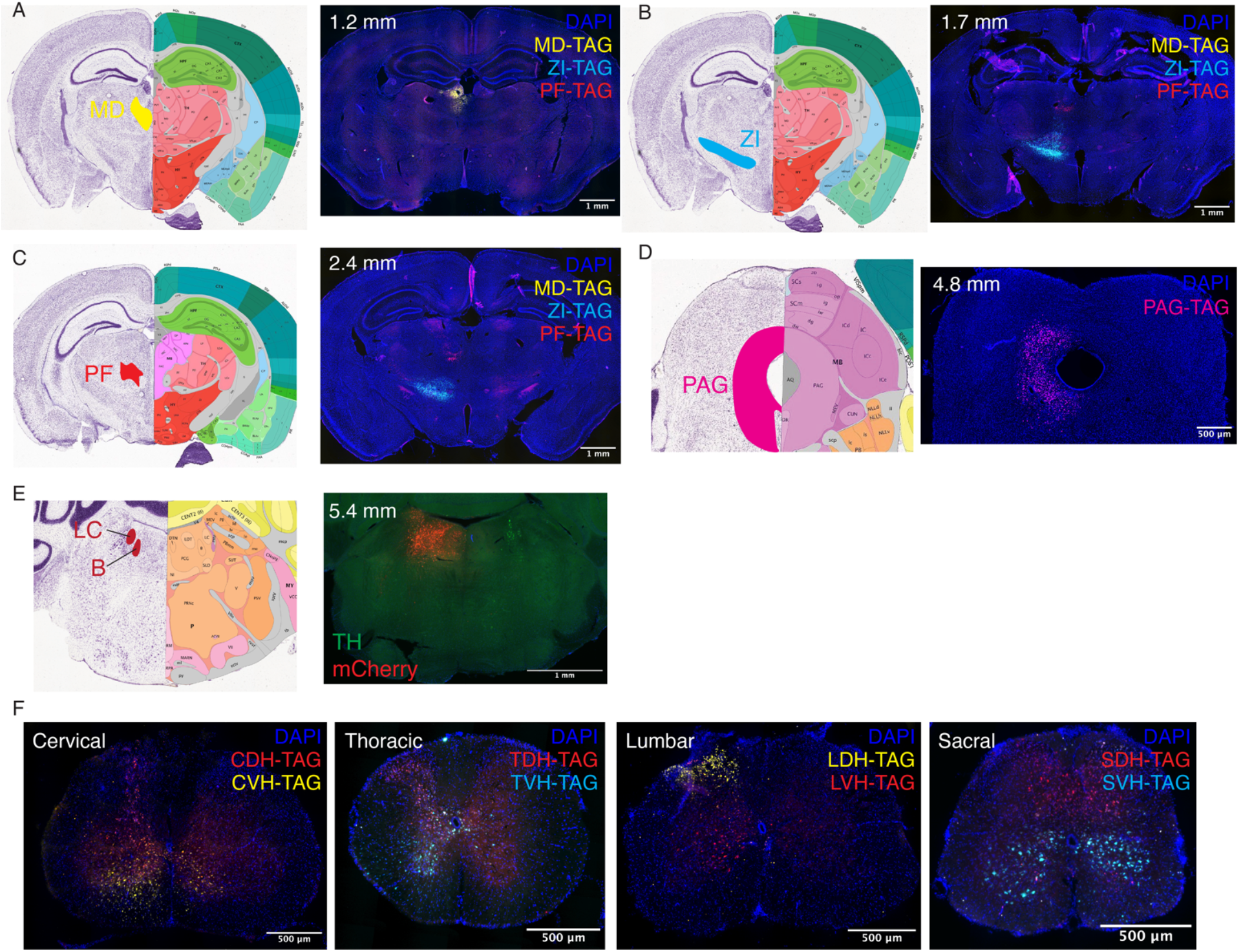
Projection-TAG expression in the injection sites. (A–D) Left, CCF brain atlas image with the injection target highlighted. Right, representative RNA-FISH images showing Projection-TAG expression in coronal brain sections from the mice profiled with Xenium. The rostro-caudal position (−mm to bregma) is shown in the top-left corner. Scale bars, 1 mm and 500 µm. **(E)** Left, CCF brain atlas image with the targets, Barrington’s nucleus (B) and locus coeruleus (LC), highlighted. Right, a representative immunofluorescence image showing viral spread in B/LC in a mouse that received an AAV2-retro-CAG-mCherry injection at the same stereotaxic coordinates used for the B/LC Projection-TAG injections. TH immunostaining marks the LC. Scale bar, 1 mm. **(F)** Representative RNA-FISH images showing the Projection-TAG expression in four spinal cord segments. SDH (DGC) injection targeted the dorsal gray commissure (DGC). Scale bars, 500 µm.

**Fig. S2.**
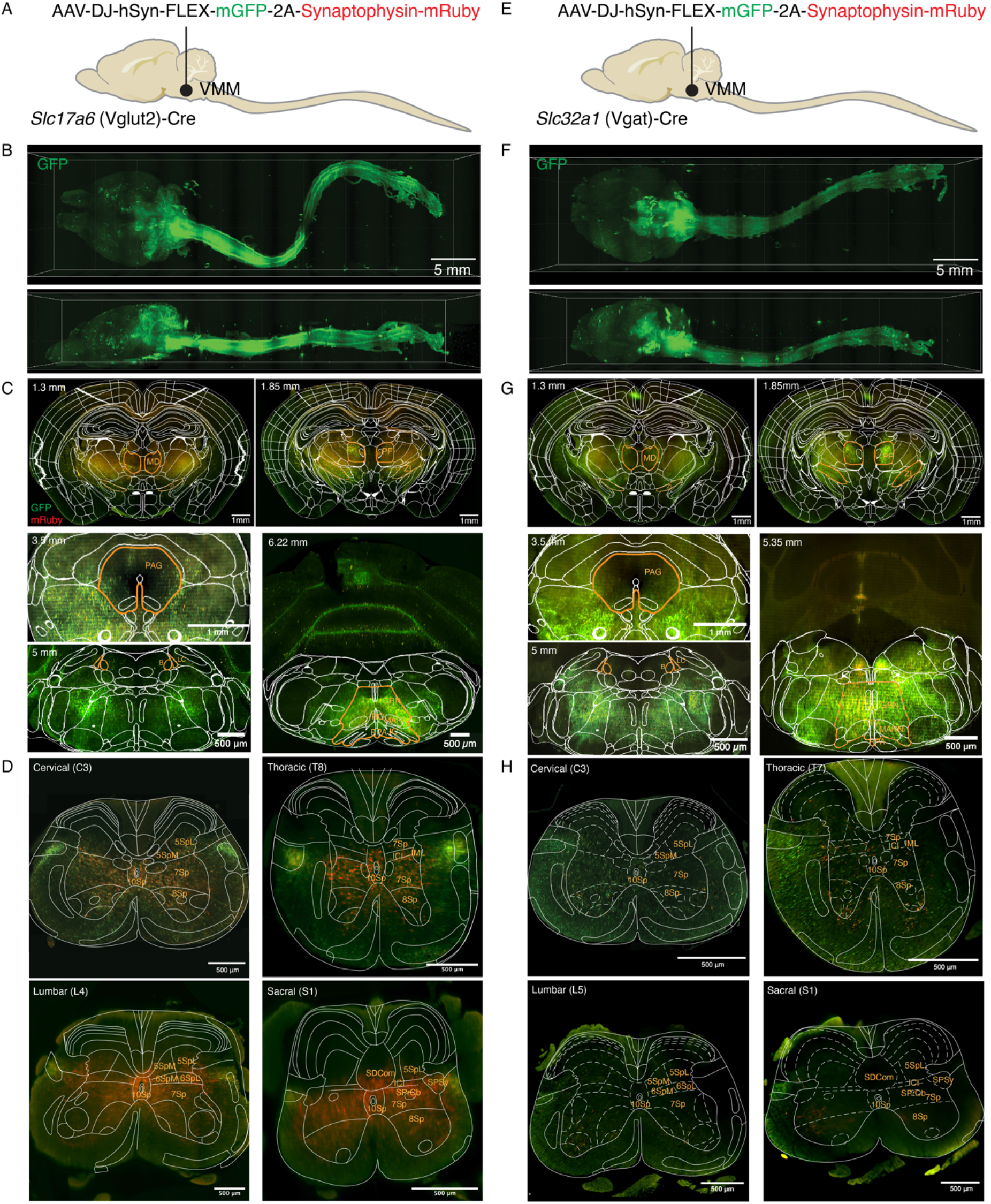
Whole brain and spinal projections of the VMM. (A, **E)** AAV-hSyn-FLEX-mGFP-2A-Synaptophysin-mRuby was injected into the VMM of *Slc17a6* (Vglut2)-Cre (A) or *Slc32a1* (Vgat)-Cre (E) mice. **(B, F)** Light-sheet images of the cleared whole brain and spinal cord showing GFP signals, dorsal (top) and lateral (bottom) views. Scale bars, 5 mm. **(C, G)** Representative light-sheet coronal brain sections at the brain targets (MD, PF, ZI, PAG, B/LC) and the VMM injection site, with GFP (axons) and mRuby (presynaptic terminals) and CCF Atlas outlines overlaid. The rostro-caudal position (−mm to bregma) is shown in the top-left corner. Scale bars, 1 mm and 500 µm. **(D, H)** Representative light-sheet spinal cord sections at cervical (C3), thoracic (T7/T8), lumbar (L4/L5) and sacral (S1) levels with spinal laminae from Allen Spinal Cord Atlas outlined and regions with substantial mRuby signals labeled. Scale bars, 500 µm. See Video S1,2 for flythroughs of the light-sheet data from the Vglut2-Cre and Vgat-Cre mice, respectively.

**Fig. S3.**
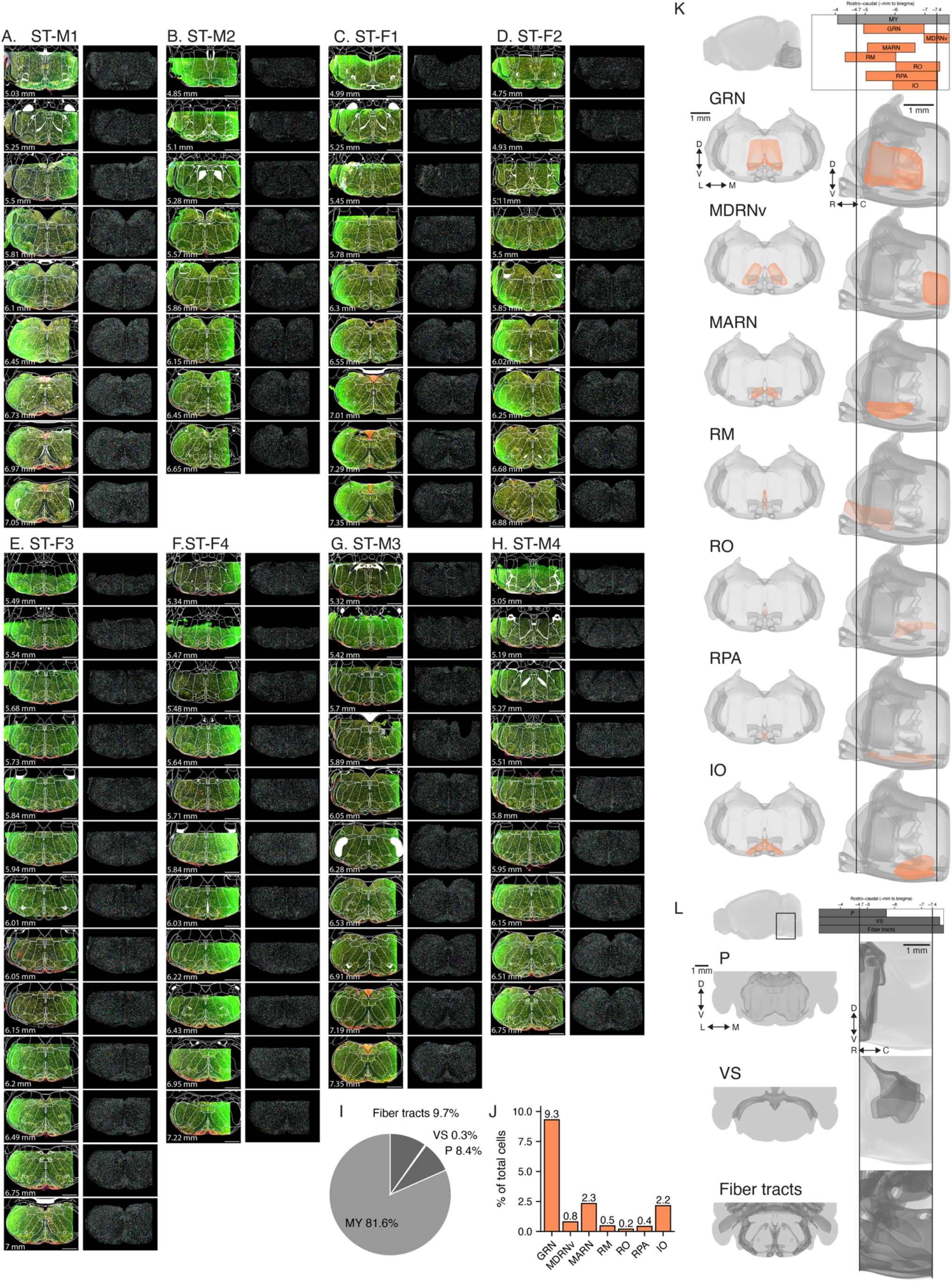
Atlas registration of Xenium sections. (A–H) Xenium sections from each of the eight mice, ordered rostral to caudal, with the rostro-caudal position (−mm to bregma) shown in the top-left corner. Left, Xenium image (green, ATP1A1, E-Cadherin, and CD45; yellow, 18S; red, Alpha-SMA and Vimentin) registered to the CCF with atlas region boundaries overlaid (white); right, cell segmentation from cells registered to the atlas. Scale bars, 1 mm. **(I)** Fraction of registered cells in the medulla (MY), pons (P), fiber tracts, and the ventricular system (VS). **(J)** Percentage of all registered cells located in each VMM region. **(K)** Three-dimensional CCF renderings of each VMM region (orange) within the medulla (gray) in coronal (left) and sagittal (right) views. Top, rostro-caudal extent of MY and each VMM region; vertical lines mark the range covered by the Xenium sections. Scale bars, 1 mm. **(L)** As S3K, for P, VS and fiber tracts.

**Fig. S4.**
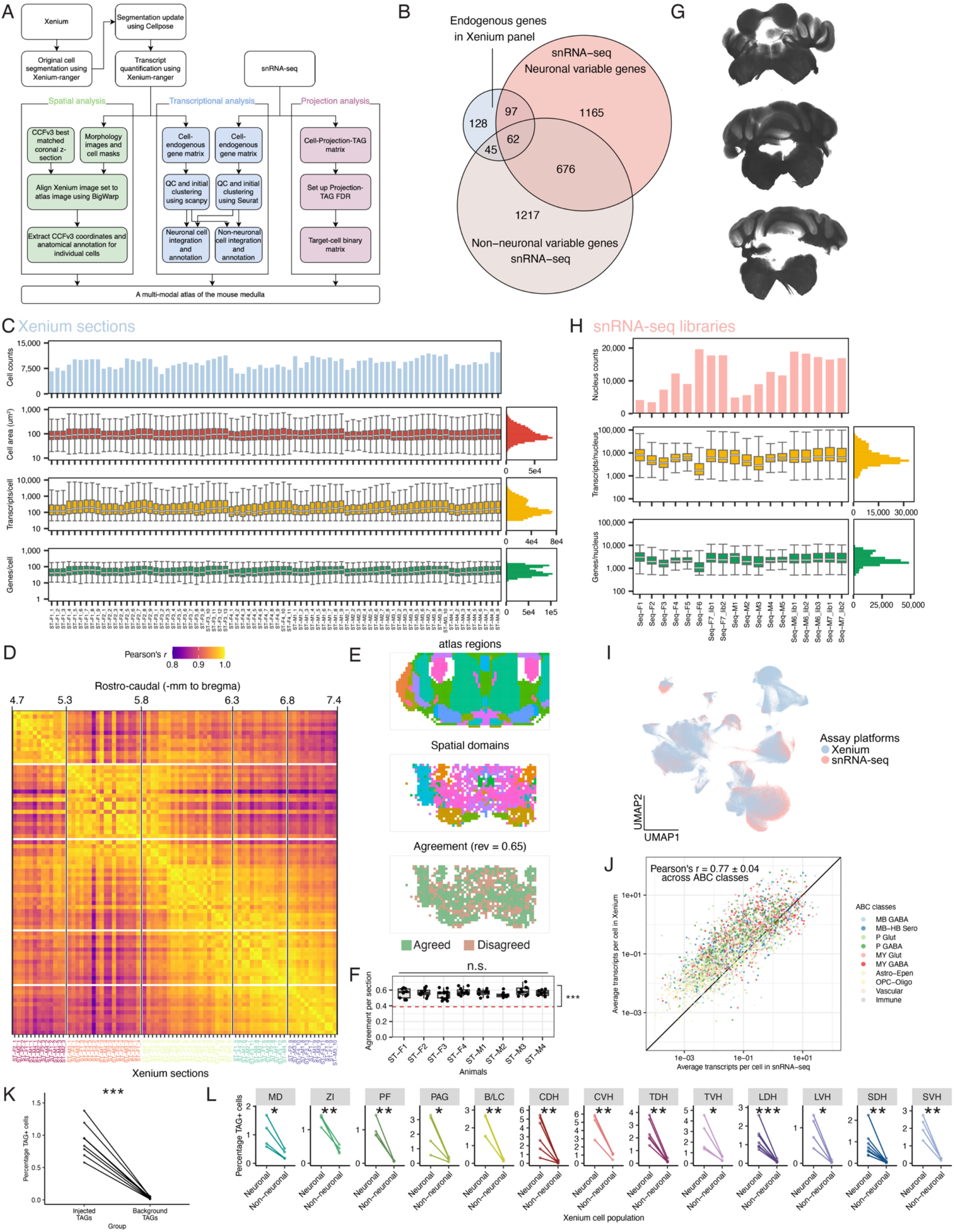
Integrated atlas quality control metrics. **(A)** The multi-modal analysis workflow. **(B)** Overlap of genes between the Xenium panel (332 endogenous genes) and the snRNA-seq data. **(C)** Xenium quality control per section (transcripts and genes per cell). **(D)** Correlation of transcriptional profiles between sections along the rostro-caudal axis. **(E)** A representative Xenium section binned into 20 × 20 µm pixels, showing CCF atlas regions (top), spatial domains (middle) and pixels that agree or disagree between the two (bottom). Spatial domains were defined by clustering neurons on the subtype composition of their 30 nearest neighbors. A pixel agrees if its spatial domain is the dominant domain of its atlas region; rev, fraction of agreeing pixels in the section. **(F)** Agreement per section between atlas regions and spatial domains for each animal. Box plots, median and interquartile range; dots, sections. Red dashed line, chance level estimated by shuffling spatial-domain labels within each section (1,000 permutations). n.s., not significant across animals, one-way ANOVA with Tukey’s HSD; ***p < 0.001, mean agreement across sections vs. chance, permutation test. **(G)** Representative images showing the micro-dissection of the VMM for snRNA-seq. **(H)** snRNA-seq quality control for the 18 libraries. **(I)** UMAP of the integrated data colored by platform. **(J)** Correlation between Xenium and snRNA-seq per transcriptional ABC class. **(K)** Projection-TAG+ rate for injected vs. background (not used) TAGs per animal. ***p < 0.001, paired two-sided t-test across animals. **(L)** Projection-TAG+ rate in neurons vs. non-neuronal cells per target. *p < 0.05, **p < 0.01, ***p < 0.001, paired two-sided t-test across animals for each target.

**Fig. S5.**
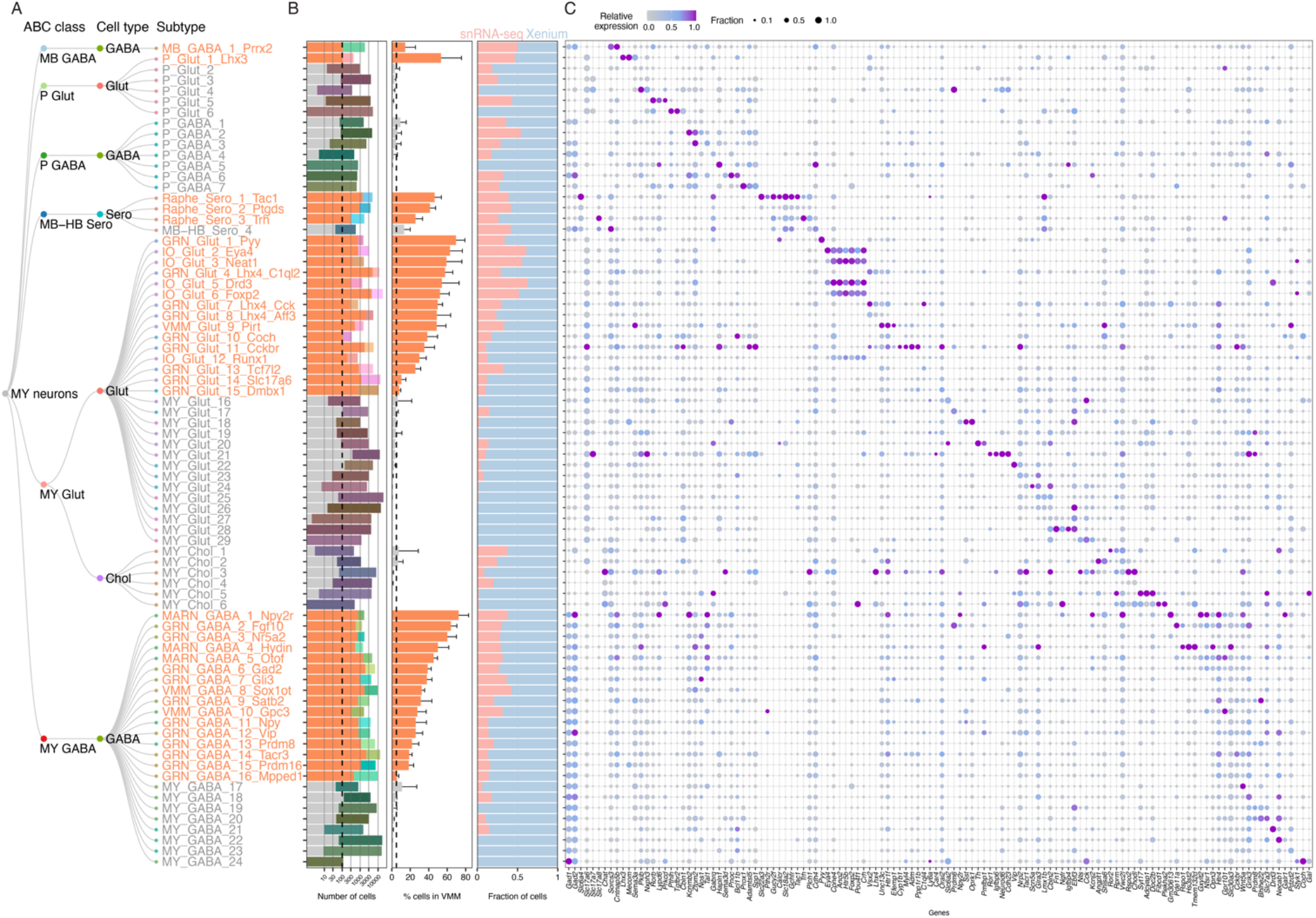
Stats and gene expression of MY neuronal subtypes. **(A)** Hierarchical tree of the 77 neuronal subtypes. Subtypes present in the VMM are labeled in orange. Neuronal cell types were classified based on neurotransmitter types. **(B)** Per subtype: number of cells (left), fraction of cells in VMM regions (middle), and distribution between platforms (right). Subtypes with at least 5% of cells averaged across animals and 100 Xenium cells in the VMM were classified as VMM-present. VMM cell number and % cutoffs are highlighted on respective plots. For VMM subtypes, number of cells assigned to VMM is shown as orange bar. **(C)** Dot plot of selected marker genes across neuronal subtypes in the Xenium data. Dot size, fraction of cells with >0 count; color, scaled mean expression.

**Fig. S6.**
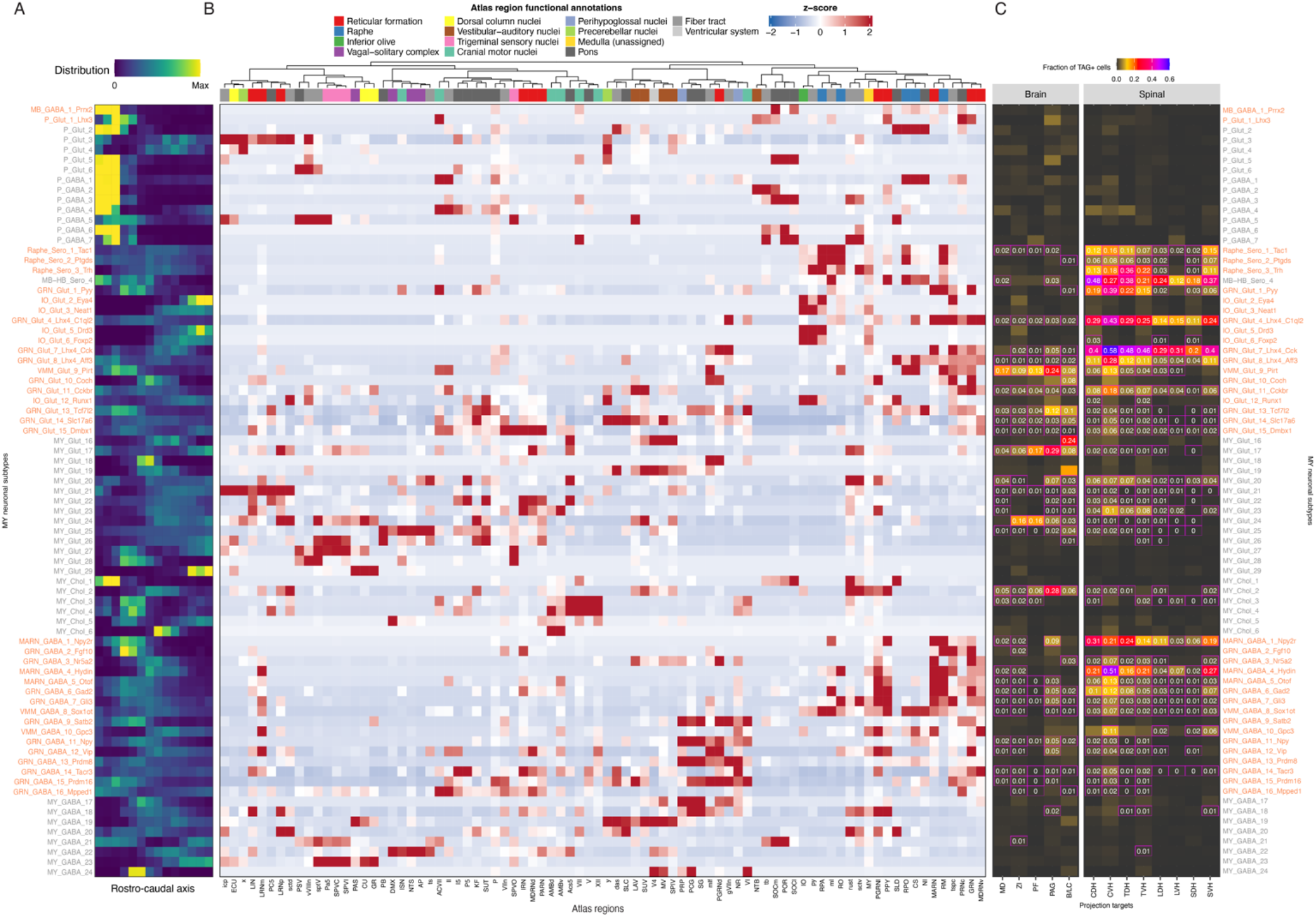
Multi-modal profiles of MY neuronal subtypes. **(A)** Rostro-caudal distribution of each neuronal subtype. **(B)** Atlas-region enrichment (z-score) of each subtype. Regions with at least 100 cells assigned are displayed. **(C)** Projection strength of each neuronal subtype to the 13 targets. Heatmap colored by fraction of TAG+ neurons, and groups significantly above the baselines were highlighted; significance was tested with one-sided paired t-tests against non-specific TAG detection and TAG detection in non-neuronal cells, and BH-adjusted across targets (Methods). See Table S5. VMM neuronal subtypes are labeled orange.

**Fig. S7.**
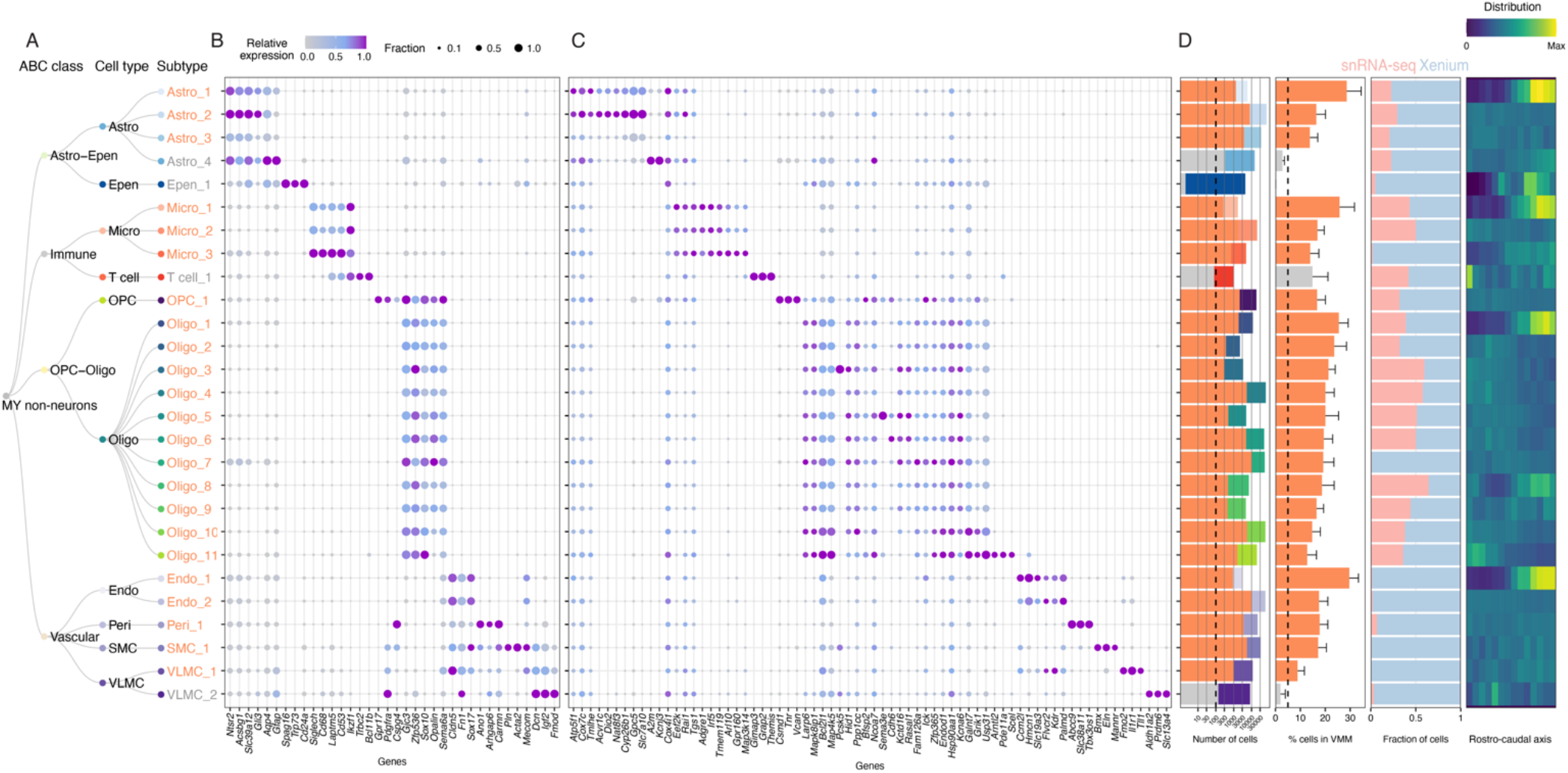
Multi-modal profiles of MY non-neuronal subtypes. **(A)** Hierarchical tree of the 27 non-neuronal subtypes. **(B, C)** Dot plots of selected marker genes across non-neuronal subtypes in Xenium (B) and snRNA-seq (C) data. Dot size, fraction of cells with >0 count; color, scaled mean expression. **(D)** Per subtype statistics and rostro-caudal distribution; 23 subtypes meet the VMM-present criterion. VMM cell number and % cutoffs are highlighted on respective plots. For VMM subtypes, number of cells assigned to VMM is shown as orange bar.

**Fig. S8.**
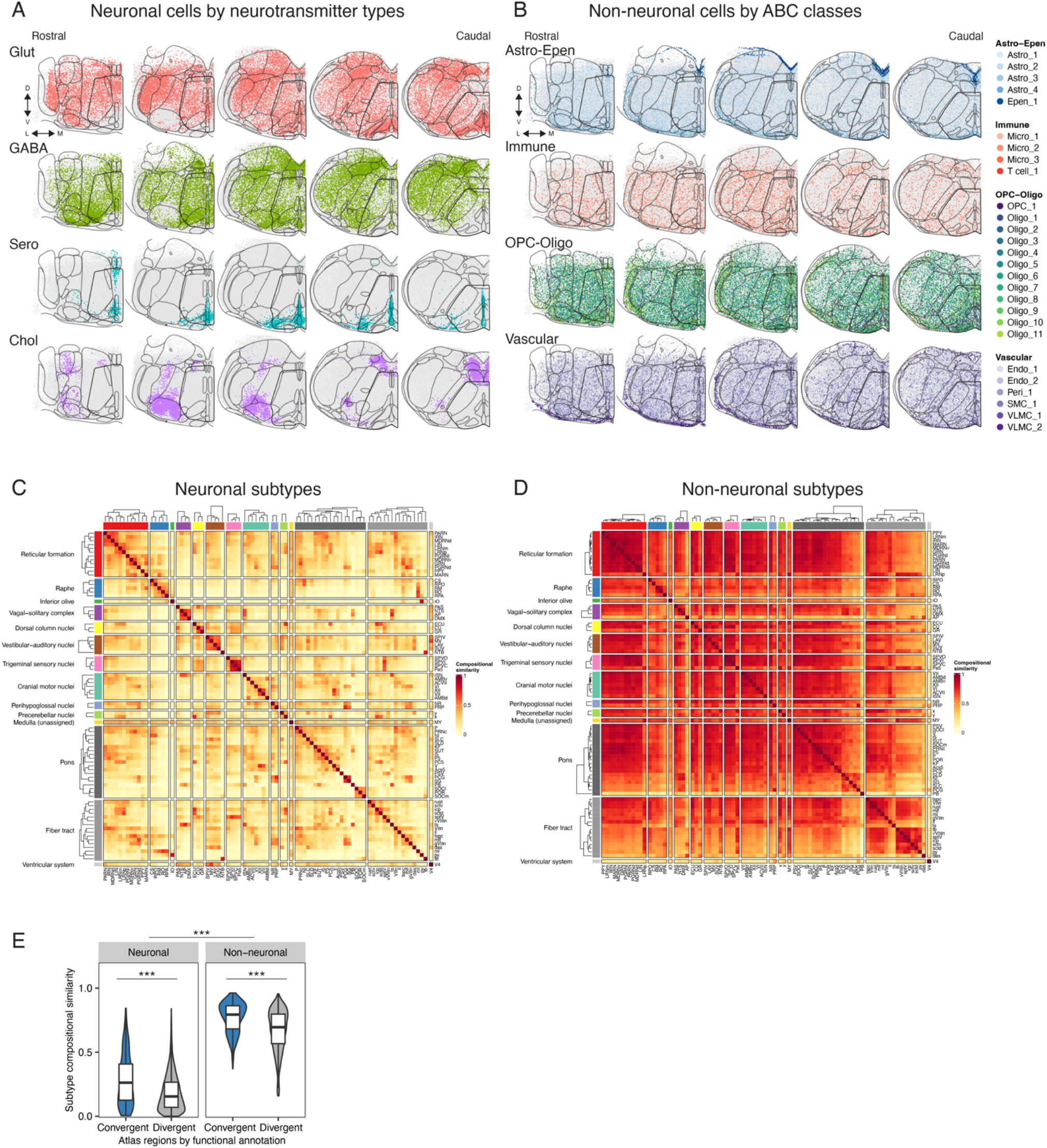
Anatomical organizations of the medulla cell types. **(A)** Neurons of each neurotransmitter type (rows) in coronal views of the medulla, generated by grouping and overlaying Xenium sections into five rostro-caudal groups (see Fig. 1B for the coordinates of each group). Only the left and midline medulla are plotted; gray lines, atlas region boundaries; black outline, VMM. **(B)** As S8A, for non-neuronal cells of each ABC class (rows), colored by subtype. **(C, D)** Compositional similarity between atlas regions computed from neuronal (C) or non-neuronal (D) subtype composition. Regions are grouped by functional annotation and ordered by hierarchical clustering within each group. Regions with at least 100 cells assigned are displayed. **(E)** Subtype compositional similarity between pairs of atlas regions with convergent or divergent functional annotation, for neuronal and non-neuronal subtypes. ***p < 0.001. ANOVA.

**Fig. S9.**
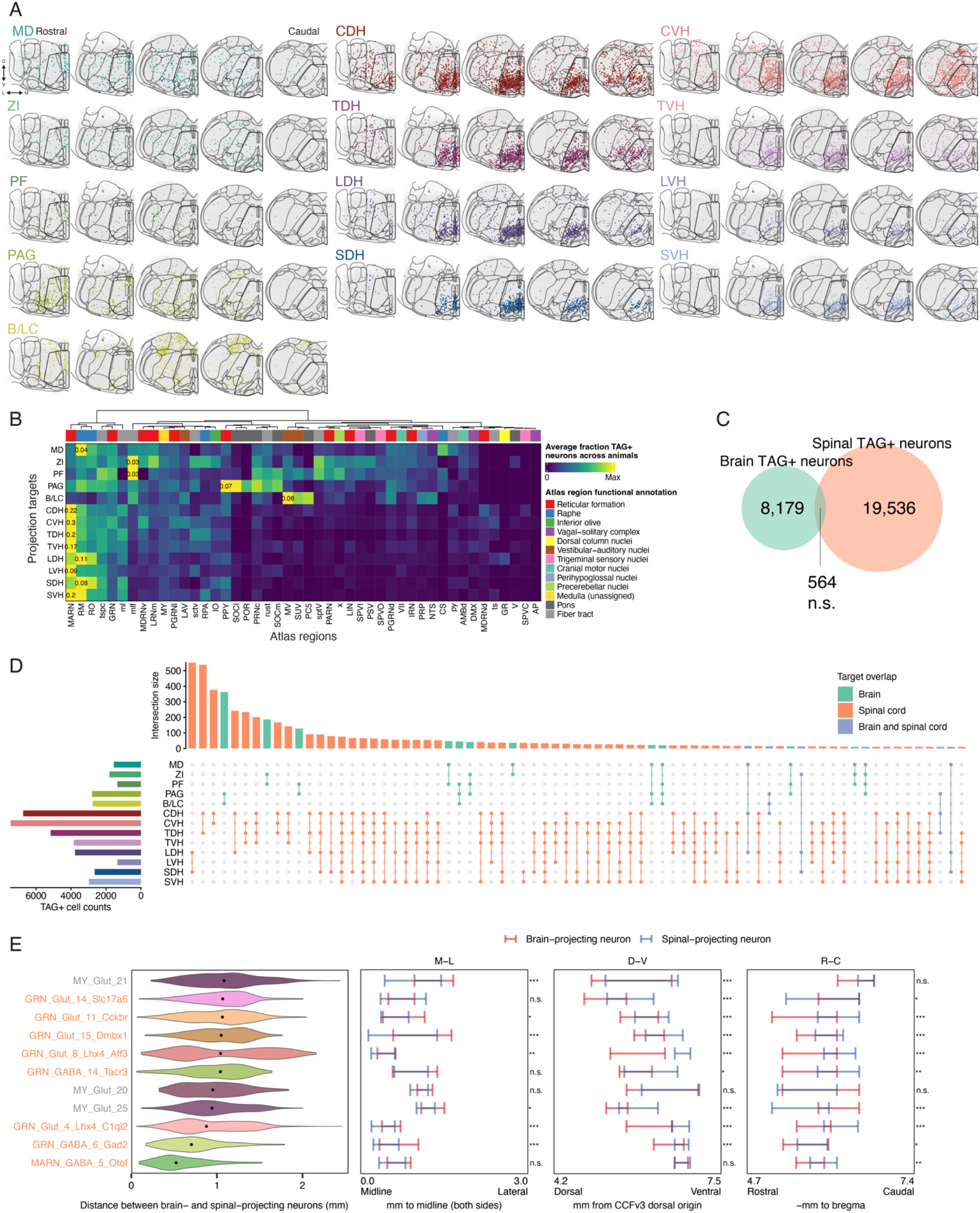
Anatomical organization of the medulla projections. **(A)** TAG+ neurons for each projection target in coronal views of the medulla, generated by grouping and overlaying Xenium sections into five rostro-caudal groups (see Fig. 1B for the coordinates of each group). Only the left and midline medulla are plotted; gray lines, atlas region boundaries; black outline, VMM. **(B)** Average fraction of TAG+ neurons across animals for each target in atlas regions with at least 100 neurons. Color is scaled to the maximum of each target, whose value is labeled; regions are colored by functional annotation and ordered by hierarchical clustering. **(C)** Overlap between brain-TAG+ and spinal-TAG+ neurons. n.s., not significant, one-sided hypergeometric test. **(D)** UpSet plot of projection-target combinations among TAG+ neurons. Left, number of TAG+ neurons for each projection target. Top, number of neurons labeled for exactly the combination of targets marked in the matrix below. Only combinations of two or more targets that occurred significantly more often than expected by chance are shown, ordered by size. Bars, dots and connecting lines are colored by the targets each combination spans: brain only, spinal cord only, or both brain and spinal cord. Significance was estimated by shuffling each Projection-TAG’s labels among neurons within each animal and subtype (10,000 permutations), which keeps each TAG’s labeling rate and leaves TAGs not injected in an animal absent; one-sided permutation p, BH-adjusted across all combinations with at least 10 neurons, adjusted p < 0.05. **(E)** Within-subtype positions of brain- and spinal-projecting neurons for subtypes containing both. Left, distance from each neuron to the centroid of the opposite projection group in the same animal; dot, median. Right, interquartile ranges of positions along the medio-lateral (distance to midline, both sides), dorso-ventral (from the CCF dorsal origin) and rostro-caudal (−mm to bregma) axes. *p < 0.05, **p < 0.01, ***p < 0.001; n.s., not significant; two-sided permutation test of the shift between brain- and spinal-projecting neurons along each axis, shuffling projection labels within each animal (5,000 permutations), BH-adjusted across all subtype and axis tests.

**Fig. S10.**
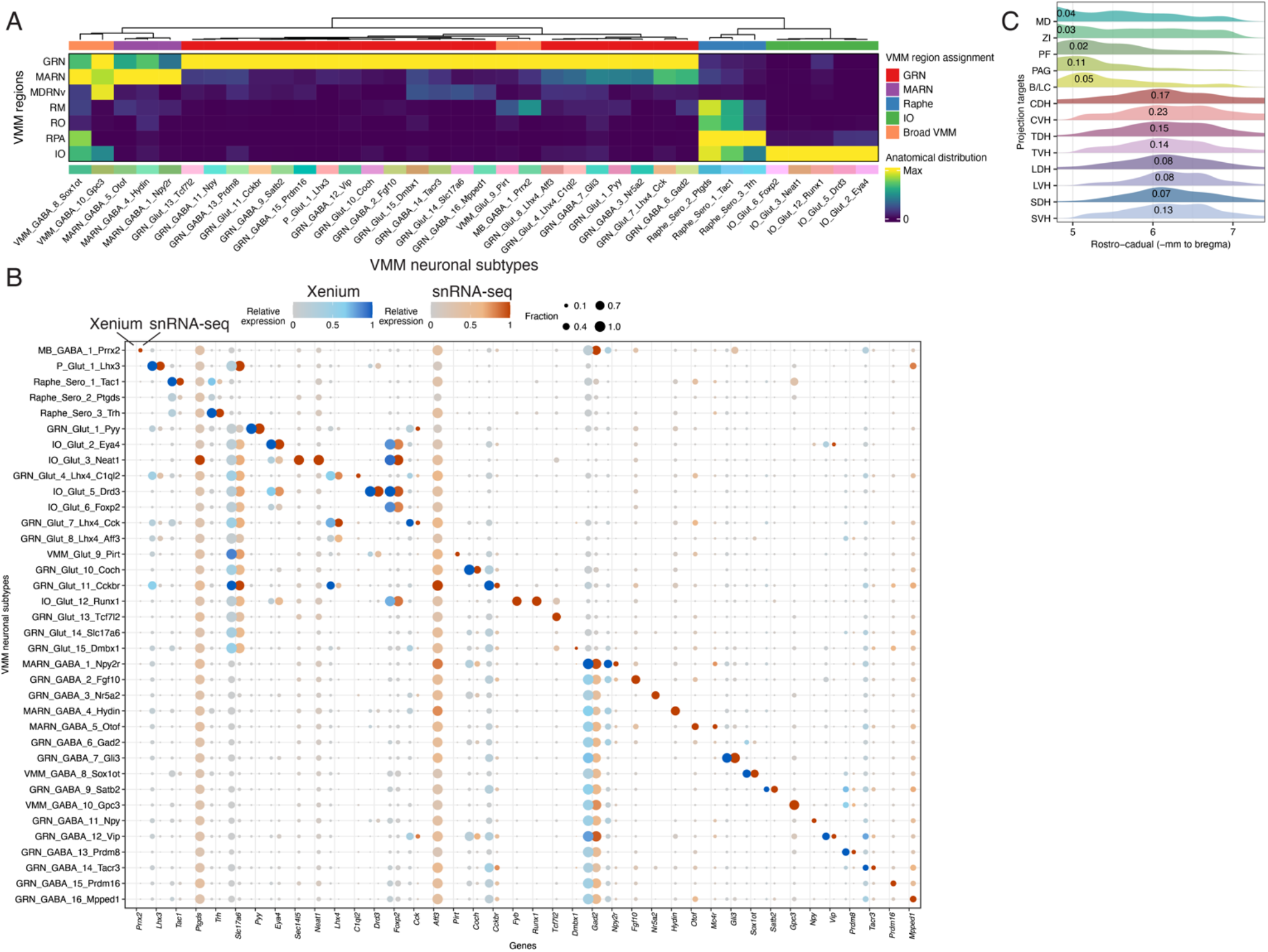
VMM neuronal subtypes. **(A)** Anatomical distribution of the 36 VMM neuronal subtypes across VMM regions, with VMM region assignment (top bar), ordered by hierarchical clustering. **(B)** Dot plot of selected marker genes in Xenium (blue) and snRNA-seq (orange). Dot size, fraction of cells with >0 count; color, scaled mean expression. Only snRNA-seq data is shown for genes outside the Xenium panel. **(C)** Smoothed fraction of TAG+ neurons along the rostro-caudal axis for each projection target (−mm to bregma), scaled to the maximum for each target. Values give the fraction of TAG+ neurons at the peak rostro-caudal location.

**Fig. S11.**
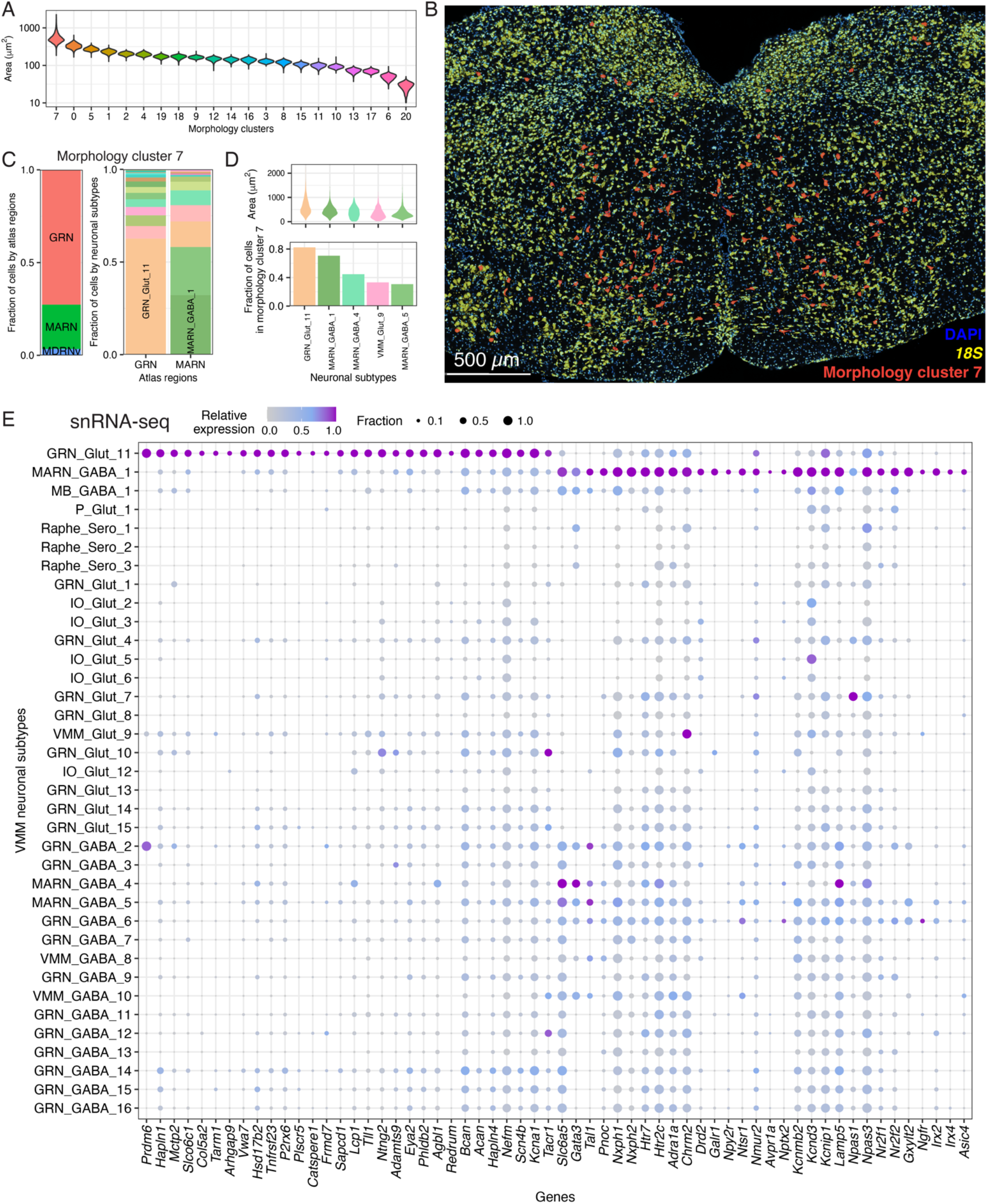
Giganto- and magno-cells. **(A)** Cell area of VMM neurons in each morphology cluster (log scale). **(B)** A representative Xenium section with segmented morphology cluster 7 cells overlaid in red. Scale bar, 500 µm. **(C)** Morphology cluster 7 cells by atlas region (left) and, within GRN and MARN, by neuronal subtype (right). **(D)** Cell area (top) and fraction of cells in morphology cluster 7 (bottom) for the five subtypes contributing most to the cluster. **(E)** Dot plot of GRN_Glut_11 and MARN_GABA_1 selected marker genes across VMM neuronal subtypes (snRNA-seq). Dot size, fraction of cells with >0 count; color, scaled mean expression. Panels C–E use short subtype names; see Table S4 for full names.

**Fig. S12.**
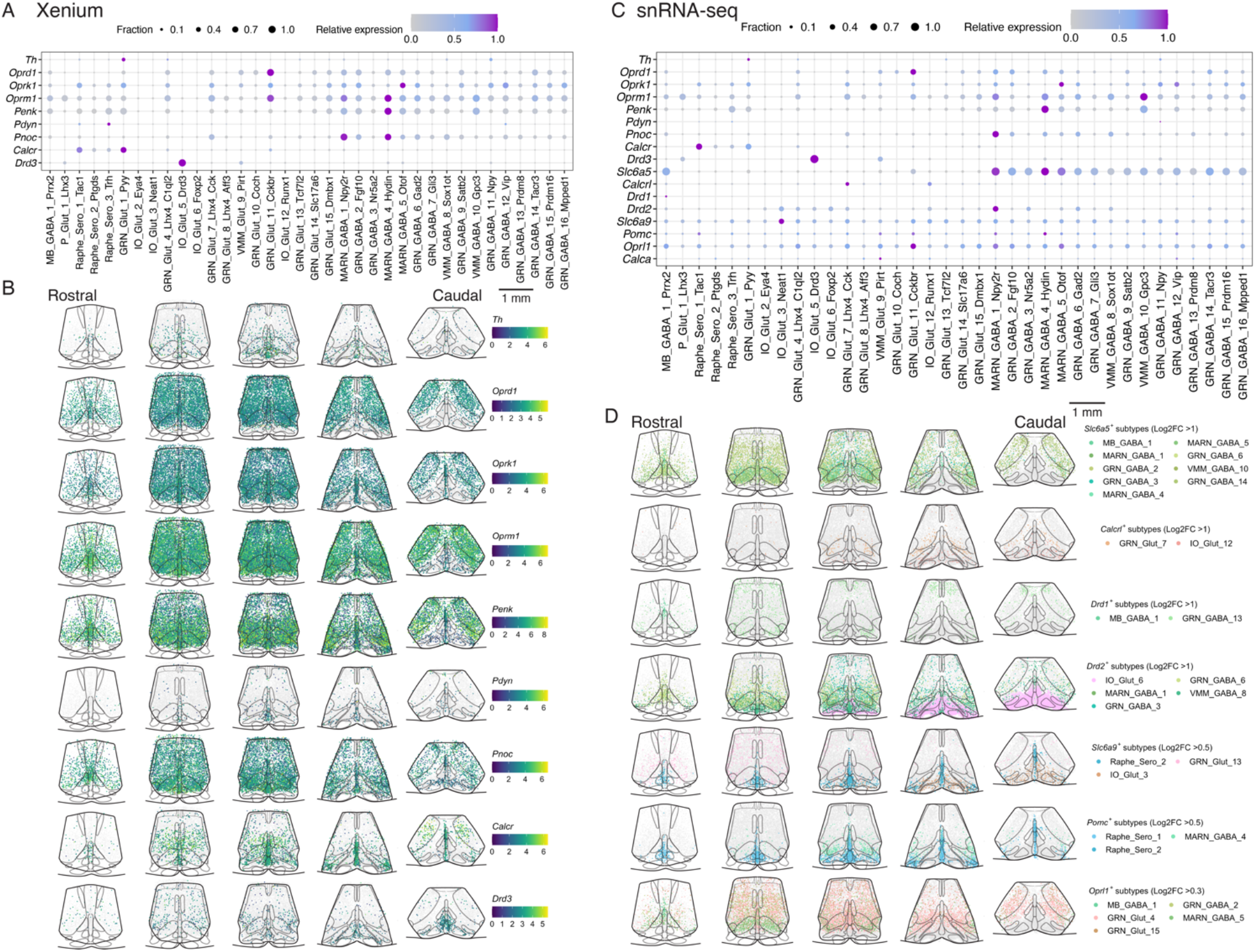
Spatial organization of neuromodulatory and pain-associated genes. **(A)** Dot plot of neuromodulatory and pain-associated genes across VMM neuronal subtypes in Xenium. Dot size, fraction of cells with >0 count; color, scaled mean expression. **(B)** Spatial expression of the genes in S12A in coronal views of the VMM, generated by grouping and overlaying Xenium sections into five rostro-caudal groups (see Fig. 1B for the coordinates of each group). Color, log-normalized expression per cell. Scale bar, 1 mm. **(C)** As S12A, for snRNA-seq, including genes absent from the Xenium panel. **(D)** VMM subtypes enriched for genes absent from the Xenium panel (snRNA-seq; log2FC > 1 and FDR < 0.05) in coronal views of the VMM grouped into five rostro-caudal groups as in S12B; cells colored by subtype. Scale bar, 1 mm. Panel D uses short subtype names; see Table S4 for full names.

**Fig. S13.**
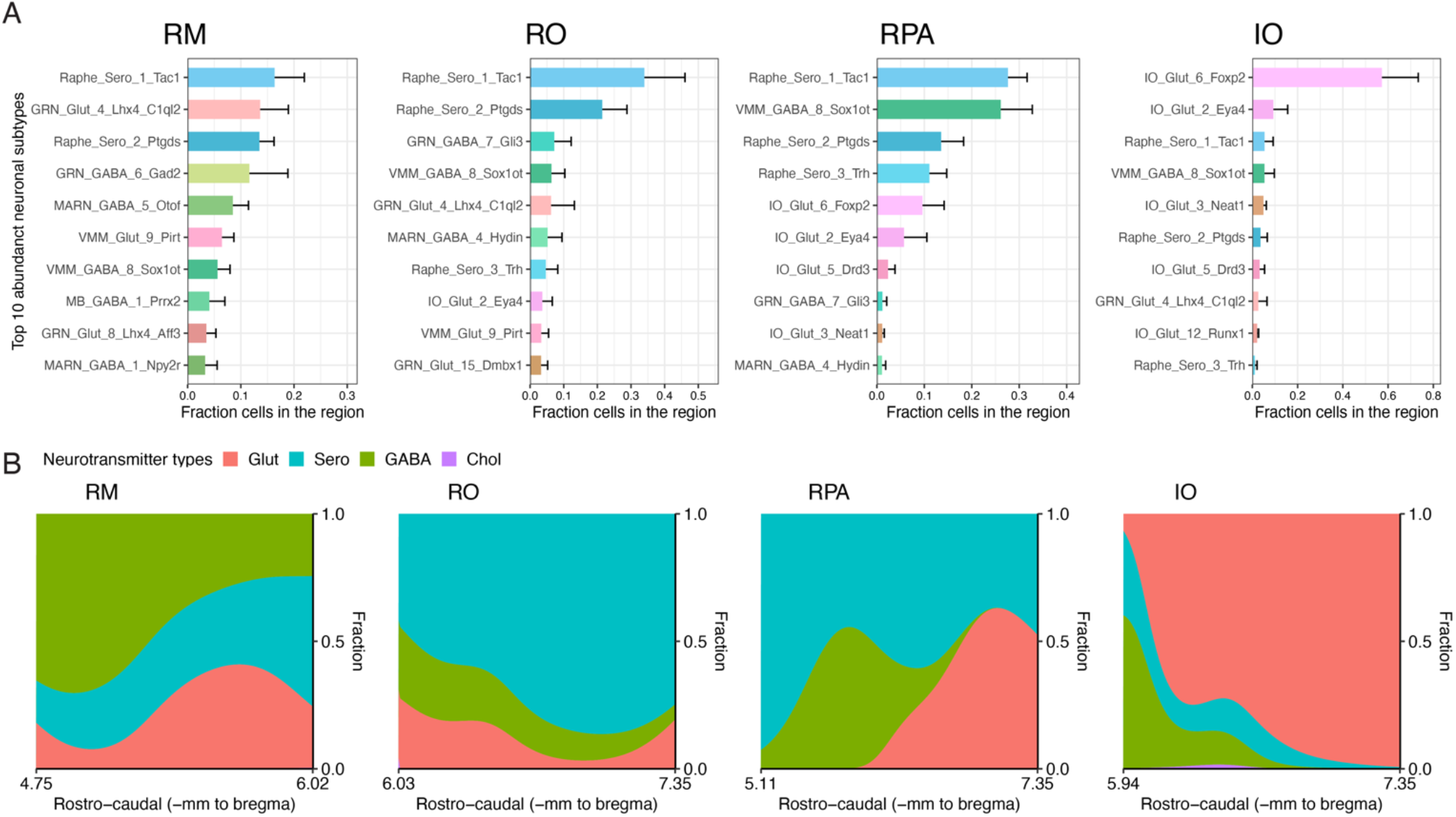
Raphe and IO neuronal subtypes. **(A)** The ten most abundant neuronal subtypes in RM, RO, RPA and IO; fraction of cells in the region, mean ± standard deviation across animals. **(B)** Neurotransmitter-type composition along the rostro-caudal axis in RM, RO, RPA and IO.

**Fig. S14.**
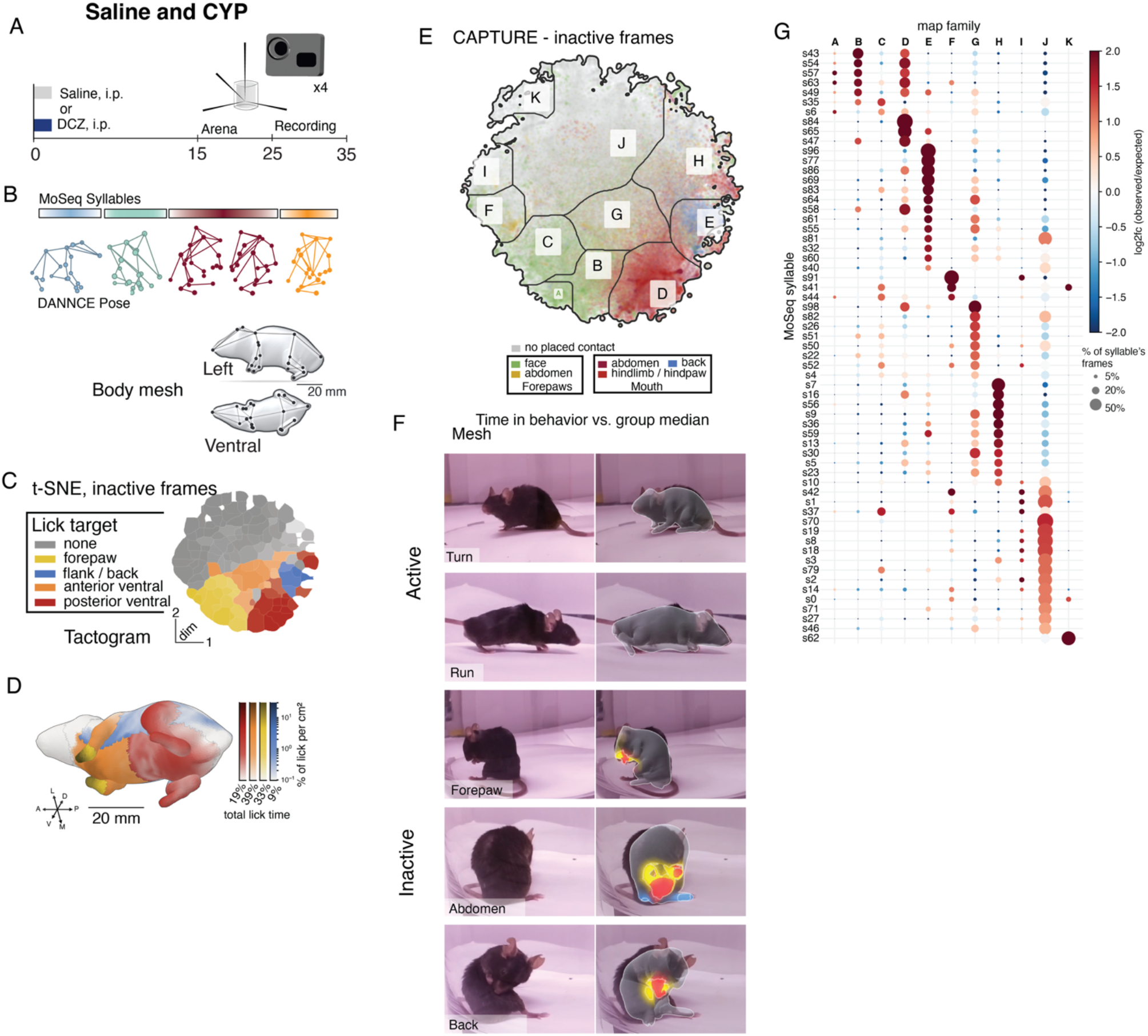
Unsupervised dissection of mouse behavior and grooming. **(A)** Recording paradigm for 4-video multicamera recording during VMM modulation. Mice were placed in the apparatus 10 minutes before recording to mitigate any stress-related behavioral diversity. **(A)** Mice were placed in a cylindrical apparatus surrounded by 3 side- and a top-view camera**. (B).** MoSeq syllables label transitions between unique body postures, and a closed-surface mesh was used to describe licking frames. **(C).** T-SNE plot of inactive frames, colored by primary body compartment. **(D)** Overlay of body compartments on a mouse mesh view from below, overlayed with licking density**. (E)** t-SNE map during inactive frames, divided into 11 families (A-K) by smoothing of watershed neighborhoods. Each point is colored by its contact point, based on a mouth or forepaw effector. **(F)** Example frames, raw video (left) and the fitted mesh overlay (right). Scored contact is drawn on the mesh surface, where mouth-body contact (red), forepaw-body contact (yellow), and hindpaw-body contact (blue) are overlayed. **(G)** Concordance confirmation between keypoint-MoSeq and mapped families in (F). MoSeq syllables (61 syllables) align with behavior classes. Dot size represents the % of the syllable’s frames in the family. Colour shows the observed/expected enrichment where the expected distribution was drawn from all of a family’s map frames.

**Fig. S15.**
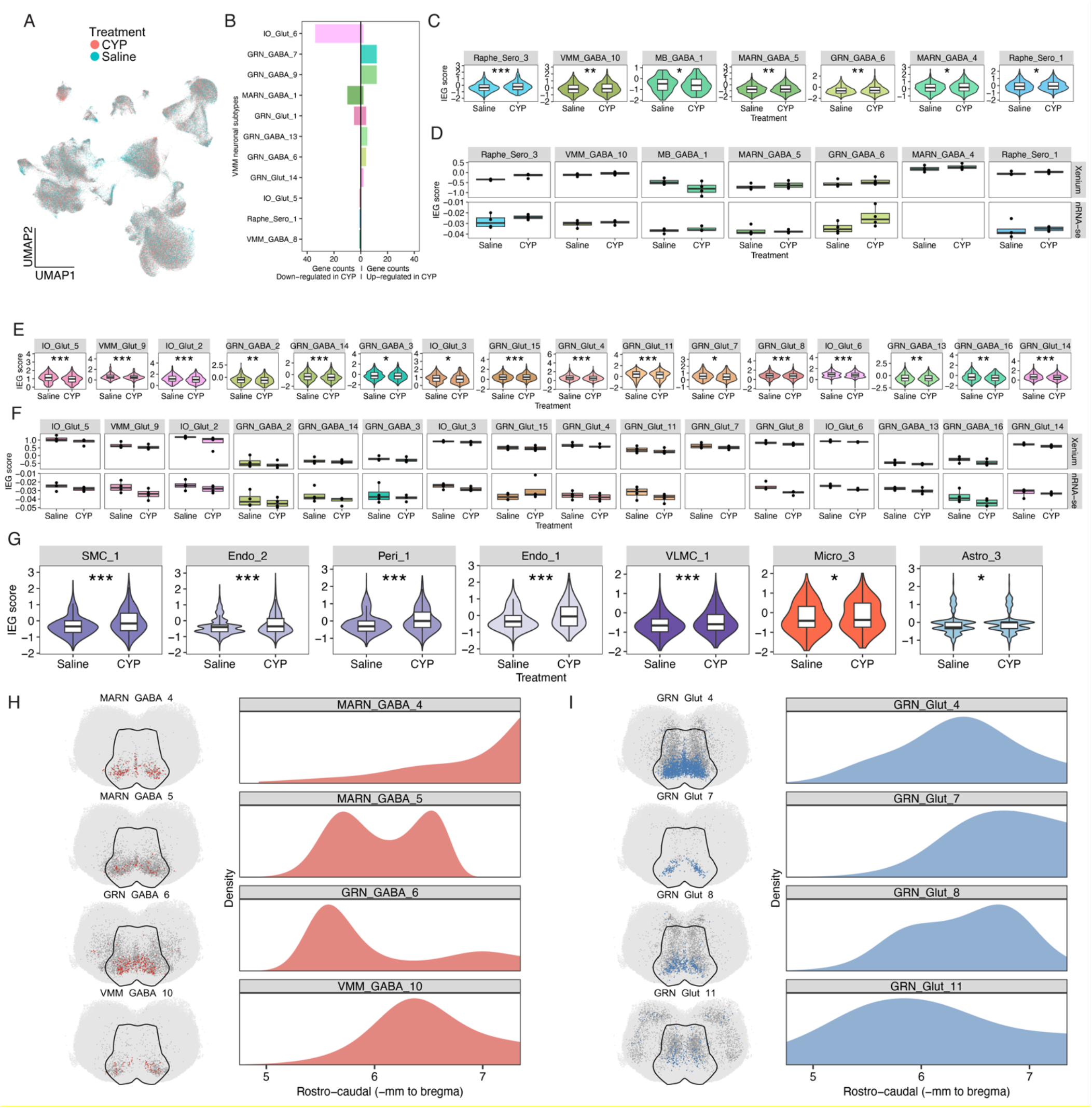
Act-seq and putative cystitis-responsive VMM neurons. **(A)** UMAP colored by treatment. **(B)** Number of differentially expressed genes per VMM neuronal subtype (pseudobulk DESeq2, CYP vs saline, Log2FC > 0.5 in either direction, FDR < 0.05). See Table S8. **(C)** IEG scores of Xenium cells, saline vs CYP, for the seven VMM neuronal subtypes with increased activity. *p < 0.05, **p < 0.01, ***p < 0.001; one-way ANOVA of IEG scores of individual Xenium cells, CYP vs saline. **(D)** Per-animal IEG scores for the subtypes in S15C, in Xenium (top) and snRNA-seq (bottom). **(E)** As S15C, for the 16 subtypes with decreased activity. **(F)** As S15D, for the subtypes in S15E. **(G)** IEG scores of the seven non-neuronal subtypes modulated by CYP (Xenium). *p < 0.05, **p < 0.01, ***p < 0.001; one-way ANOVA of IEG scores of individual Xenium cells, CYP vs saline. **(H)** Each of the four *Ntsr1*-high GABAergic subtypes in a coronal view of all Xenium sections overlaid (left; red, sacral spinal-projecting; dark gray, not sacral spinal-projecting; light gray, all other cells; black outline, VMM) and the smoothed rostro-caudal density of its sacral spinal-projecting neurons (right). **(I)** As S15H, for the four *Vsx2*-high glutamatergic subtypes (blue, sacral spinal-projecting). Panels B–F, H and I use short subtype names; see Table S4 for full names.

